# FishNALM: A Family of DNA Language Models for Economically Important Fish Genomics

**DOI:** 10.64898/2026.12.30.777456

**Authors:** Bo Wang, Zhiyong Cao, Qi Fang, Shuo Wang, Yiliang Wei, Wanting Zhang, Yingyin Cheng, Yonghua Sun, Mijuan Shi, Xiao-Qin Xia

## Abstract

With the rapid growth of fish genomic resources, deciphering regulatory information and identifying functional variants from DNA sequences has become a central challenge in fish functional genomics. However, lineage-specific foundation models for fish genomes are still lacking. Here, we present FishNALM, a family of DNA foundation language models pretrained on genomes from 8 core cyprinid species and 20 diverse fish species. We further established FishGUE, a fish genomics benchmark comprising 17 tasks covering chromatin features, transcription factor binding sites, promoter identification and splice-site recognition. FishNALM showed the best or highly competitive overall performance, with FishNALM-8L reaching an average MCC of 0.853. Further analyses showed particularly strong performance on chromatin-related regulatory tasks, robust promoter prediction across different context lengths and good cross-species generalization in splice-site prediction. Embedding, attention and attribution analyses indicated that FishNALM learned biologically relevant representations of functional regions and element-specific internal response patterns. In zero-shot analyses, FishNALM captured sequence signals associated with mutational consequences and prioritized low-frequency variants in real population data. Together, FishNALM provides a lineage-specific foundation-model framework for molecular phenotype prediction and functional variant interpretation in fish genomes. Pretrained models are publicly available on Hugging Face, together with an online prediction platform.

**GRAPHICAL ABSTRACT:** 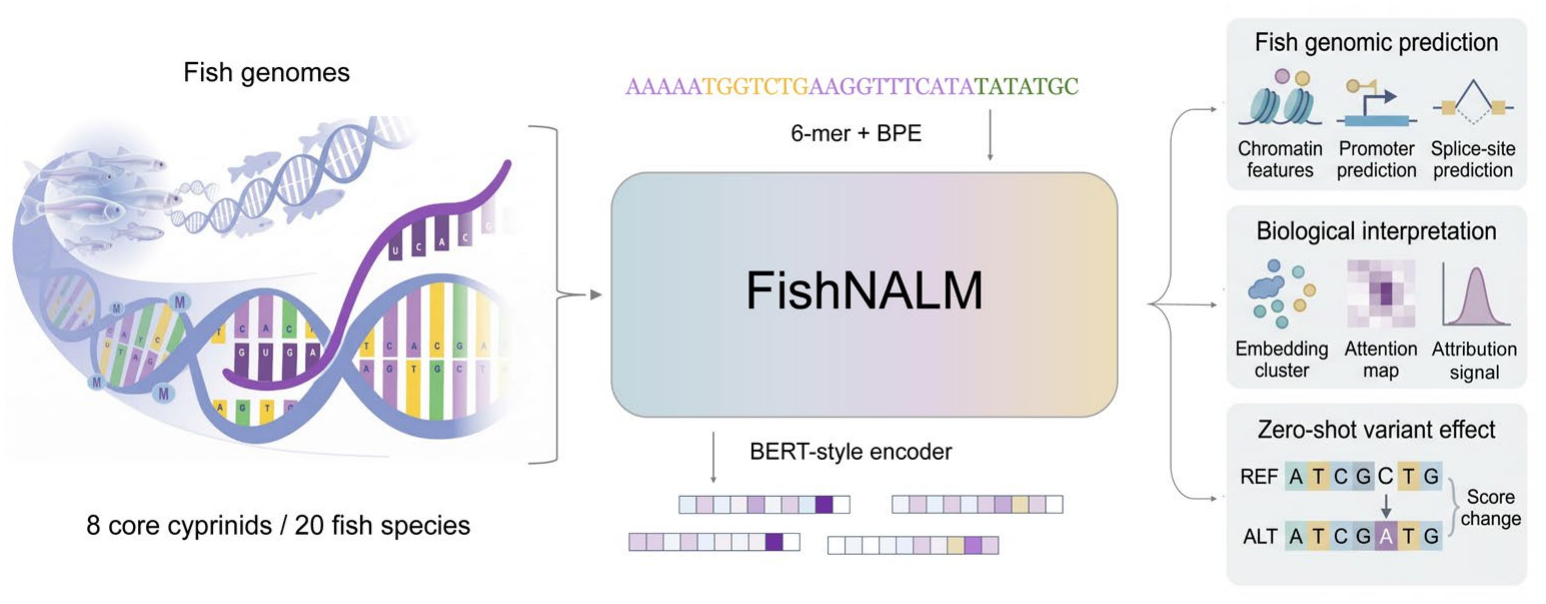

## INTRODUCTION

In the past two decades, advances in high-throughput sequencing technologies have led to a rapid increase in the number of available fish genomes, greatly promoting research in vertebrate evolution, functional genomics, and molecular breeding (Zhou et al. 2024a; Houston et al. 2020; Spaink et al. 2014). To date, more than 200 fish genomes have been sequenced and deposited in public databases (Yang et al. 2020b), and this number is expected to continue increasing substantially in the coming decades (Fan et al. 2020). However, generating a genome assembly for a species is only the first step toward understanding genomic processes. Deciphering how DNA sequences encode molecular functions, phenotypes, and fitness remains a fundamental goal in biology. DNA sequences contain information on functional genomic elements, including promoters, enhancers, and transcription factor (TF) binding sites (Sahu et al. 2022). However, the underlying motifs of these elements are both diverse and redundant, making their identification in large eukaryotic genomes highly challenging. This not only complicates the study of noncoding genome evolution, but also limits our understanding of genomic variation in fish and its epigenetic regulatory mechanisms.

In recent years, large self-supervised language models originating from natural language processing have opened new possibilities for interpreting genomic sequences (Bommasani et al. 2021). Models such as BERT (Devlin et al. 2019) and GPT (OpenAI et al. 2024) have shown that pretraining on massive unlabeled text corpora, with masked-token prediction or next-token prediction as the learning objective, enables the learning of general-purpose representations that can be efficiently transferred to a wide range of downstream tasks. This is particularly valuable in biology, especially in fish genomics, where high-quality labeled datasets are often limited. Nevertheless, foundation models can be fine-tuned for specific downstream tasks using relatively small amounts of labeled data. This self-supervised learning framework has already achieved remarkable success in protein science, where the task is to predict amino acids in large-scale protein sequence datasets (Rives et al. 2021; Jumper et al. 2021). Among these, models such as ProtTrans (Elnaggar et al. 2022) and ProBERT (Brandes et al. 2022) have shown strong performance in tasks including protein structure (Jumper et al. 2021) and function prediction (Marquet et al. 2022).

Building on the success of protein language models, language models for DNA sequences have also developed rapidly (Zhai et al. 2025b; Zhou et al. 2024b; Ji et al. 2021; Nguyen et al. 2024; Brixi et al. 2026; Dalla-Torre et al. 2025; Shen et al. 2026; Fishman et al. 2025). Early work such as DNABERT (Ji et al. 2021) pretrained the BERT architecture on the human genome and outperformed conventional supervised models in tasks such as promoter identification and transcription factor binding site prediction. Subsequently, a series of general-purpose DNA foundation models emerged, including Evo (Nguyen et al. 2024), which was pretrained on prokaryotic and phage genomes; Nucleotide Transformer (Dalla-Torre et al. 2025), which was developed using hundreds of diverse genomes; and Evo2 (Brixi et al. 2026), which was trained on large-scale multispecies data spanning the tree of life. These models have shown good generalization across tasks such as regulatory element identification, evolutionary constraint modeling, and variant effect prediction, suggesting that multispecies pretraining helps capture conserved sequence patterns across species. In addition to general-purpose models, genome language models tailored to specific taxa have also begun to emerge. In plants, models such as AgroNT (Mendoza-Revilla et al. 2024), PlantCaduceus (Zhai et al. 2025b), and the subsequent PlantCAD2 (Zhai et al. 2025a) have substantially improved the performance of cross-species gene annotation and variant effect prediction through pretraining on multiple plant genomes. Together, these studies indicate that taxon-specific pretraining can better capture lineage-specific regulatory grammar and therefore outperform general-purpose models on related tasks.

However, although existing DNA language models have made substantial progress in multispecies settings or in specific taxa such as plants and microorganisms, dedicated foundation models for fish genomes are still lacking. Fish are among the most species-rich groups of extant vertebrates (Near et al. 2012). As the dominant group within fishes, teleosts have undergone a lineage-specific whole-genome duplication event during evolution (Jaillon et al. 2004), giving rise to highly diverse genome structures and gene regulatory features (Braasch et al. 2016; Ravi and Venkatesh 2018). These characteristics make fish an important system for evolutionary research (Volff 2005), functional genomics, and aquaculture breeding (Johnston et al. 2024), while also suggesting that their regulatory grammar may differ substantially from that of mammals or plants. Models trained on human or broadly multispecies data may therefore be insufficient to fully capture fish-specific sequence patterns and long-range regulatory features, thereby limiting their performance and interpretability in fish-related tasks.

To address this gap, we developed a foundation DNA model specifically for fish genomes, named FishNALM (Fish Nucleic Acids Language Model), with the aim of capturing lineage-specific regulatory encoding and improving the performance of downstream genomic analysis tasks in aquatic species. We built four language models under two data scales and two model-size settings. The pretraining data were derived from the genomes of eight representative cyprinid species and 20 phylogenetically diverse fish species, and the model sizes were approximately 90 million and 310 million parameters. On this basis, we conducted a multi-level evaluation of FishNALM. First, we established FishGUE (Fish Genomics Unified Evaluation), a unified benchmark for fish genomics prediction, and systematically compared the performance of FishNALM with that of representative existing DNA foundation models across 17 tasks covering chromatin features, transcription factor binding sites, promoter identification, and splice-site recognition. We then examined the biological relevance and internal representational structure of the features learned by FishNALM through embedding-space analysis, attention pattern analysis, and attribution analysis. Furthermore, we evaluated the ability of FishNALM to predict mutation effects in a zero-shot setting, testing whether it could prioritize potentially functionally important variants solely on the basis of changes in sequence representations in the absence of supervised labels. Together, these results indicate that lineage-specific pretraining in fish can effectively improve the ability of DNA language models to capture the regulatory grammar of fish genomes and signals associated with functional variation. To facilitate use and reuse by researchers in this field, pretrained FishNALM models and related resources are publicly available on Hugging Face, an interactive online prediction server is provided, and project documentation is available on GitHub.

## RESULTS

### A family of DNA language models for fish genomes

In this study, we constructed a family of DNA language models for fish genomes, termed FishNALM (Fig. 1). FishNALM comprises four pretrained models (Supplementary Table 1) that were systematically scaled along two dimensions: training data scale and model size. At the data level, the models were built using either eight core cyprinid genomes or 20 diverse fish genomes; at the model level, two parameter regimes were implemented, with approximately 90M and 310M parameters, respectively. All four models adopt a Transformer-based (Vaswani et al. 2023) BERT-style encoder architecture and use masked language modeling (MLM) (Devlin et al. 2019) as a unified pretraining objective, thereby establishing a comparable and scalable foundation-model framework for fish genomics.

**Fig. 1.**
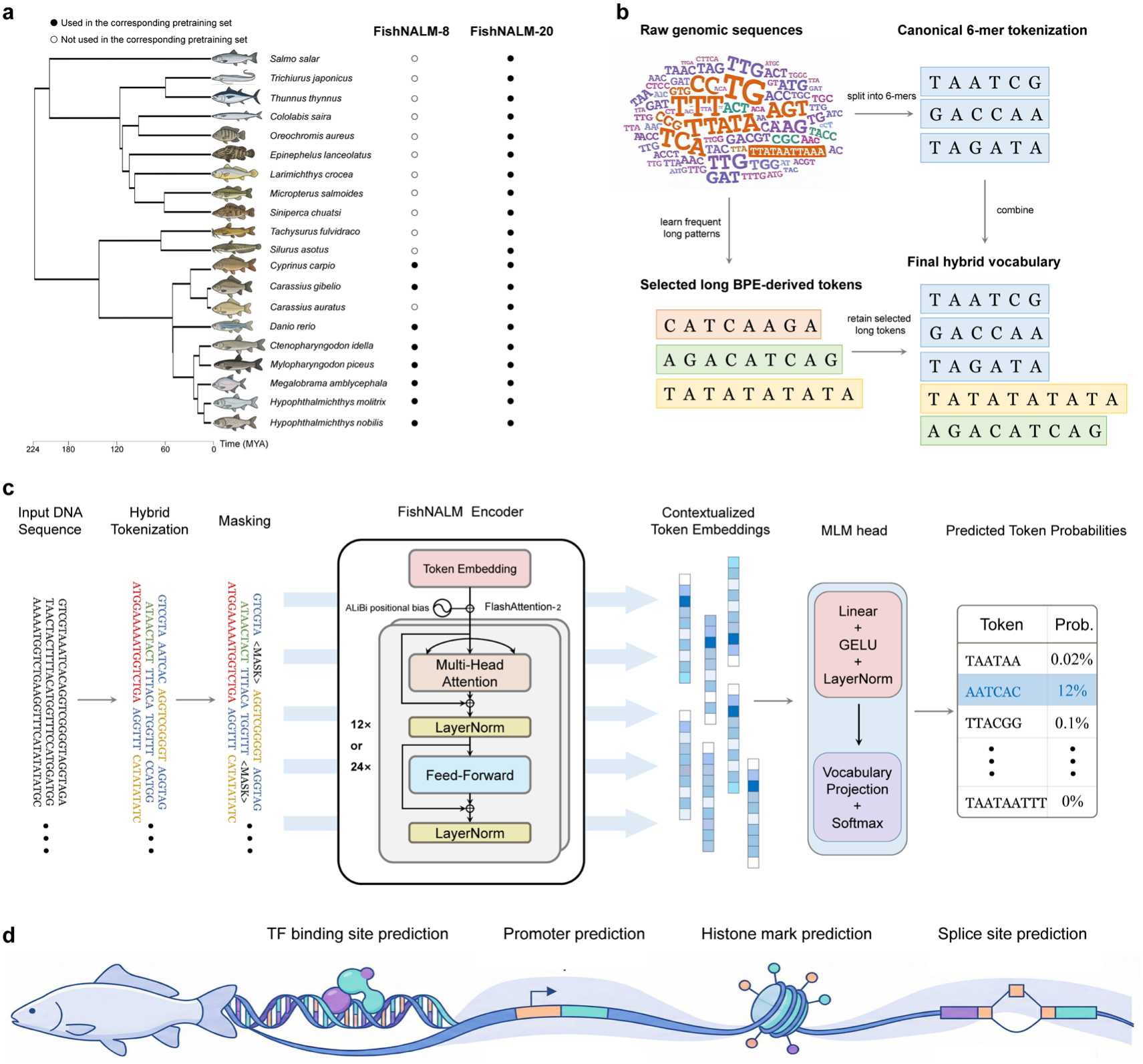
| FishNALM: a family of DNA language models for fish genomes and its overall framework. a, Pretraining species composition of FishNALM. The phylogenetic relationships on the left were compiled from the TimeTree database, and the species used for pretraining FishNALM-8 and FishNALM-20 are indicated on the right. Filled circles denote species included in pretraining, whereas open circles denote species not included. FishNALM-8 was pretrained on eight core cyprinid genomes, whereas FishNALM-20 was further expanded to 20 diverse fish genomes. b, Schematic of the hybrid tokenization strategy used in FishNALM. Raw genomic sequences were segmented into standard 6-mers, and frequent longer sequence patterns derived by byte-pair encoding (BPE) were incorporated together with the standard 6-mer vocabulary to form a hybrid vocabulary. c, Schematic of the FishNALM architecture and pretraining workflow. Input DNA sequences were tokenized with the hybrid vocabulary and then processed by the FishNALM encoder, a BERT-style Transformer with 12 or 24 encoder blocks, followed by an MLM head for masked-token prediction. d, Schematic of the downstream applications of FishNALM, including transcription factor binding-site prediction, promoter prediction, histone modification prediction and splice-site prediction.

For pretraining data construction, we did not simply concatenate genome sequences from different species. Instead, we organized the training corpus in a targeted manner according to the compositional characteristics of fish genomes (Supplementary Fig. 1). FishNALM-8 was built from eight core cyprinid genomes to capture sequence patterns shared among closely related fish, whereas FishNALM-20 was further expanded to 20 diverse fish genomes to increase coverage of sequence features across a broader range of fish lineages (Fig. 1a; Supplementary Table 2). Given the substantial differences among fish genomes in genome size, assembly quality, and repeat composition (Rhie et al. 2021; Reinar et al. 2023) (Supplementary Table 3), we applied a unified preprocessing procedure to the raw genomes and imposed stratified control over the training corpus based on fixed-length sequence windows (Supplementary Table 4). This yielded a more balanced fish pretraining corpus that was more conducive to learning functionally relevant sequences.

In terms of sequence representation, we adopted a hybrid tokenization strategy combining 6-mers and byte-pair encoding (BPE) (Fig. 1b). Fixed-length 6-mer tokenization can provide stable representations of local sequence motifs and short-range context, and has become a relatively mature representation scheme in current DNA language models (Ji et al. 2021; Dalla-Torre et al. 2025; Mendoza-Revilla et al. 2024). However, relying solely on fixed k-mers is insufficient to fully capture the variable-length repetitive fragments and longer-range recurrent sequence patterns that are widespread in fish genomes. To address this limitation, we introduced byte-pair encoding (BPE) (Sennrich et al. 2016) on top of the 6-mer scheme, allowing the vocabulary to further incorporate high-frequency variable-length subsequences. This design preserves the stable characterization of local motifs while improving the model’s ability to represent longer repeat-related patterns and more complex sequence structures, thereby making the token units better reflect the true compositional features of fish genomes (Supplementary Fig. 2).

In model design, all FishNALM models consistently adopted a BERT-style encoder and the MLM pretraining paradigm, with an input length of 512 tokens (Fig. 1c). We further incorporated ALiBi positional bias (Press et al. 2021) and FlashAttention-2 (Dao 2023) to support efficient training. On this basis, two parameter scales, base and large, were implemented (Supplementary Table 1). Compared with existing representative genomic language models, FishNALM retains the core Transformer framework while introducing a fish-specific pretraining scheme and a hybrid tokenization strategy tailored to fish genomes (Supplementary Table 5). Therefore, FishNALM is not merely a simple extension of a single model, but rather a systematically designed fish DNA foundation-model framework spanning data coverage, sequence representation, and model scale.

As a family of fish DNA language models systematically expanded in both training-species breadth and model size, FishNALM provides a unified framework for subsequent downstream evaluation. Based on this model family, we further applied FishNALM to multiple fish-related genomic prediction tasks, including transcription factor binding site, promoter, histone modification, and splice site prediction (Fig. 1d), and systematically evaluated its performance in the following sections. The pretrained FishNALM models and related resources are publicly available at https://huggingface.co/bioinfoihb, and an interactive online platform is also provided at http://bioinfo.ihb.ac.cn/fishnalm.

### Performance of FishNALM on the fish genomics prediction benchmark

To comprehensively evaluate the practical utility of FishNALM for fish genomics prediction, we systematically compared it with several representative general-purpose DNA foundation models, including DNABERT-1(Ji et al. 2021), DNABERT-2 (Zhou et al. 2024b), Nucleotide Transformer (NT_v1 and NT_v2 series) (Dalla-Torre et al. 2025), HyenaDNA (Nguyen et al. 2023), Caduceus (Schiff et al. 2024), and Evo2 (Brixi et al. 2026), under a unified evaluation framework across 17 downstream tasks covering chromatin features, promoter prediction and splice-site recognition (Fig. 2; Supplementary Table 6). Overall, FishNALM exhibited the best or among the most competitive overall performance on this benchmark. FishNALM-8L achieved the highest mean Matthews correlation coefficient (MCC) across all 17 tasks, reaching 0.853, followed closely by FishNALM-20L. Meanwhile, the FishNALM family delivered the best performance in 15 of the 17 tasks. Across task categories, FishNALM showed its most pronounced advantage on chromatin-related tasks, displayed greater robustness to input length in promoter prediction, and maintained stable and competitive cross-species generalization in splice-site prediction across multiple fish species.

**Fig. 2.**
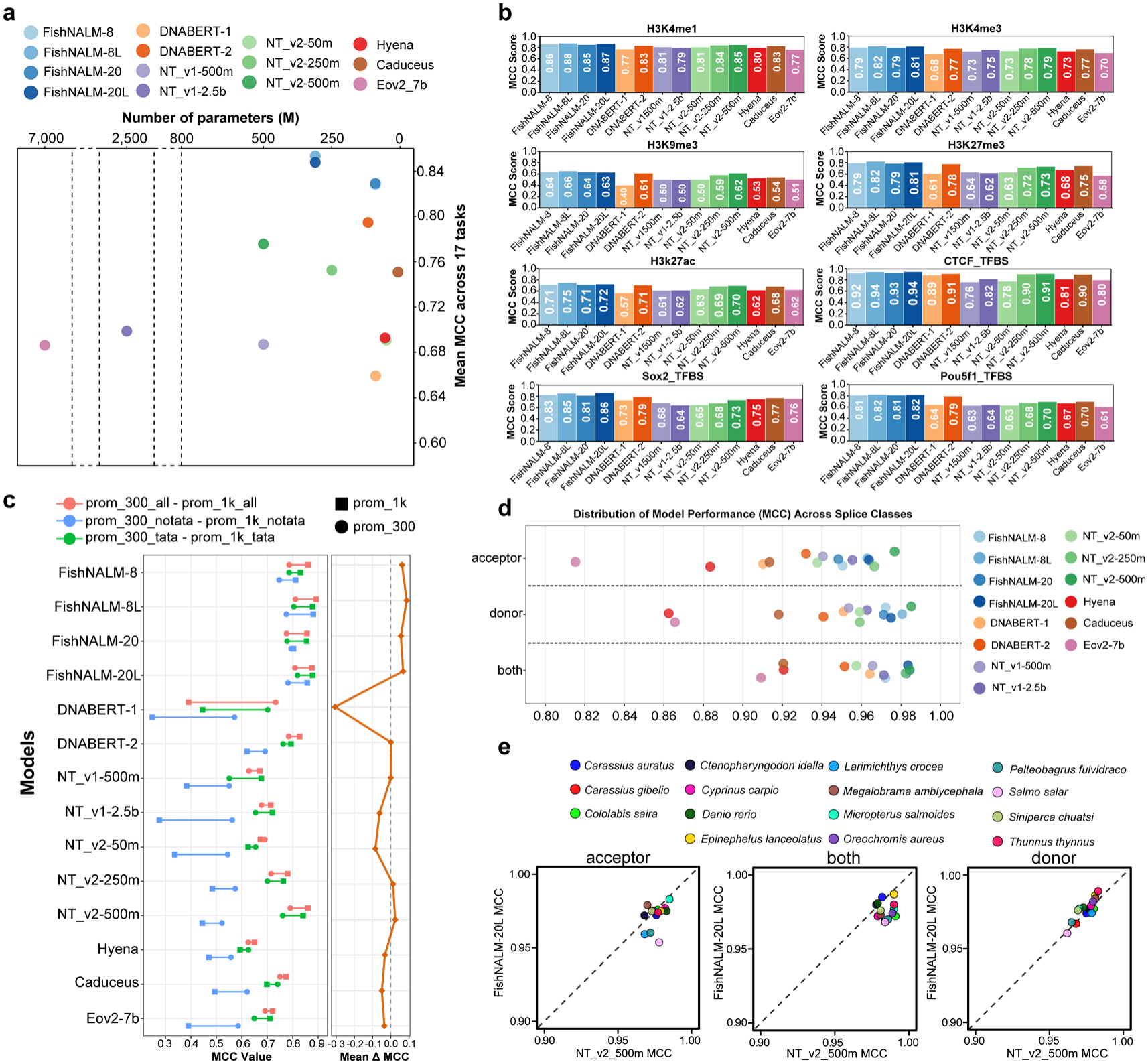
| Overall performance of FishNALM on the fish genomics prediction benchmark. a, Overall comparison of models across 17 downstream tasks. Each point represents one model, with the x axis indicating the number of model parameters and the y axis indicating the mean MCC across all 17 tasks. b, Model performance on chromatin-related tasks, including five histone mark prediction tasks (H3K4me1, H3K4me3, H3K9me3, H3K27me3 and H3K27ac) and three transcription factor binding-site prediction tasks (CTCF, Pou5f1 and Sox2). Bar height indicates the MCC of each model on the corresponding task. c, Performance on promoter prediction tasks across different input lengths and promoter categories. The left panel shows the MCC of each model on the all, TATA and non-TATA promoter datasets under the 300-bp and 1-kb settings. The right panel shows the mean ΔMCC between the paired 300-bp and 1-kb tasks. d, Distribution of model performance across splice-site prediction tasks of different categories, including acceptor, donor and both. Each point represents the MCC of one model for the corresponding splice-site category. e, Species-level comparison between FishNALM-20L and NT_v2-500m for splice-site prediction across multiple fish species. Each point represents one species. The dashed line indicates equal performance between the two models, and points above the dashed line indicate better performance of FishNALM-20L than NT_v2-500m. Unless otherwise indicated, MCC values shown in the figure are averaged over three independent runs.

#### The FishGUE benchmark and overall model comparison

We established a unified fish genomics prediction benchmark, FishGUE (Table 1). This benchmark comprises 17 downstream tasks spanning three representative regulatory sequence prediction problems, including chromatin feature prediction, promoter prediction, and splice-site prediction. The task input lengths range from 200 to 2500 bp, and the training set sizes vary from 1,720 to 48,815 samples. Except for the splice-site tasks, which were constructed using data from multiple fish species, the remaining tasks were primarily based on zebrafish data.

**Table 1.** | Composition of the FishGUE benchmark used in this study.

| Category | Task | Species | Sequence length (bp) | Train / Val / Test |
|---|---|---|---|---|
| Histone mark prediction | H3K4me1 | *Danio rerio* | variable (≤2500) | 48815 / 6102 / 6102 |
| Histone mark prediction | H3K4me3 | *Danio rerio* | variable (≤2500) | 47482 / 5935 / 5936 |
| Histone mark prediction | H3K9me3 | *Danio rerio* | variable (≤2500) | 40125 / 5016 / 5016 |
| Histone mark prediction | H3k27ac | *Danio rerio* | variable (≤2500) | 27611 / 3451 / 3452 |
| Histone mark prediction | H3K27me3 | *Danio rerio* | variable (≤2500) | 27017 / 3377 / 3378 |
| TF binding-site prediction | CTCF | *Danio rerio* | 800 | 28526 / 3566 / 3566 |
| TF binding-site prediction | Pou5f1 | *Danio rerio* | 800 | 11128 / 1391 / 1391 |
| TF binding-site prediction | Sox2 | *Danio rerio* | 800 | 9717 / 1215 / 1215 |
| Promoter prediction | Core promoter | *Danio rerio* | 300 | 17222 / 2153 / 2153 |
| Promoter prediction | Core promoter (TATA) | *Danio rerio* | 300 | 3464 / 433 / 434 |
| Promoter prediction | Core promoter (non-TATA) | *Danio rerio* | 300 | 13757 / 1720 / 1720 |
| Promoter prediction | Promoter | *Danio rerio* | 1000 | 17222 / 2153 / 2153 |
| Promoter prediction | Promoter (TATA) | *Danio rerio* | 1000 | 3464 / 433 / 434 |
| Promoter prediction | Promoter (non-TATA) | *Danio rerio* | 1000 | 13757 / 1720 / 1720 |
| Splice-site prediction | Splicing (acceptor) | Cyprinidae (5 species) | 600 | 17200 / 2150 / 2150 |
| Splice-site prediction | Splicing (donor) | Cyprinidae (5 species) | 600 | 17200 / 2150 / 2150 |
| Splice-site prediction | Splicing (both) | Cyprinidae (5 species) | 600 | 27600 / 3450 / 3450 |

The FishGUE benchmark includes 17 fish genomic prediction tasks covering histone marks, transcription factor binding sites, promoters and splice sites. For each task, we report the species source, input sequence length and dataset split sizes for training, validation and testing. Histone mark, transcription factor binding-site and promoter datasets were generated from Danio rerio, whereas splice-site datasets were compiled from five cyprinid species.

The FishNALM family consistently occupied the leading positions in the overall performance distribution (Fig. 2a). In contrast, although the general-purpose DNA foundation models spanned a parameter range from tens of millions to billions, their overall average performance did not surpass that of FishNALM. Specifically, FishNALM-8L and FishNALM-20L achieved mean MCC values of 0.853 and 0.848, respectively, across the 17 tasks, both exceeding those of the strongest general-purpose baselines, DNABERT-2 (0.795) and NT_v2-500m (0.776). Moreover, the FishNALM family delivered the best performance in 15 of the 17 tasks. Notably, when compared with models of similar parameter scale, both FishNALM-8L and FishNALM-20L showed higher mean MCC values; even when compared with larger general-purpose models, FishNALM still maintained an overall lead. Within the FishNALM family, the 310M-parameter variants consistently outperformed the 90M-parameter variants overall, suggesting that under a fish lineage-specific pretraining framework, increased model capacity contributes to better overall robustness across diverse tasks. The detailed results for each task category are presented below.

#### Prediction of chromatin-related regulatory signals

Chromatin-related tasks provide a critical setting for testing whether a model can recognize regulatory syntax directly from raw DNA sequences (Zhou and Troyanskaya 2015). To this end, we systematically evaluated FishNALM on five histone modification tasks and three transcription factor binding-site prediction tasks (Fig. 2b). These datasets were not derived from a single condition, but rather integrated ChIP-seq signals from multiple zebrafish tissues and developmental stages, including embryonic brain, embryonic trunk, muscle, and early embryonic samples (see Methods), thereby covering chromatin environments across diverse developmental states. Meanwhile, the selected histone marks included not only H3K4me1, H3K4me3, and H3K27ac, which are associated with active regulation, but also H3K9me3 and H3K27me3, which are linked to repressive chromatin states (Policarpi et al. 2024). The three transcription factor binding-site tasks included Pou5f1, Sox2, and CTCF, among which Pou5f1 and Sox2 are closely related to transcriptional regulation during early development (Lee et al. 2013), whereas CTCF is a key factor involved in higher-order chromatin organization and the establishment of cis-regulatory boundaries (Nora et al. 2017). Therefore, this group of tasks evaluates not only the model’s ability to identify local sequence motifs, but also whether it can recover more complex chromatin signals associated with developmental regulation from sequence alone.

Within this task category, FishNALM showed its most pronounced overall advantage (Fig. 2b). Across the eight chromatin-related tasks, the best results were all achieved by the FishNALM family. Specifically, FishNALM-8L attained the highest MCC on all five histone modification tasks, reaching 0.876 for H3K4me1, 0.818 for H3K4me3, 0.656 for H3K9me3, 0.823 for H3K27me3, and 0.747 for H3K27ac. Among the three transcription factor binding-site tasks, FishNALM-20L achieved the highest MCC on CTCF and Sox2, with values of 0.944 and 0.860, respectively, whereas the best result for Pou5f1 was obtained by FishNALM-8L, with an MCC of 0.823. At the category level, FishNALM-8L achieved a mean MCC of 0.784 across the five histone modification tasks, substantially higher than the strongest general-purpose baselines, DNABERT-2 (0.741) and NT_v2-500m (0.737); across the three transcription factor binding-site tasks, FishNALM-20L reached a mean MCC of 0.875, again exceeding that of DNABERT-2 (0.833). Notably, the advantage of FishNALM was not limited to the relatively easier active-mark tasks, but also extended to the more challenging repressive chromatin tasks: on H3K9me3 and H3K27me3, FishNALM-8L outperformed the strongest general-purpose baseline by 0.040 and 0.046, respectively. Meanwhile, FishNALM also maintained a leading position across the three key transcription factor binding-site tasks, Pou5f1, Sox2, and CTCF, indicating that the model can not only recognize local binding motifs, but also more effectively capture the composite sequence features associated with early embryonic developmental regulation and chromatin architectural organization.

#### Promoter prediction across different context lengths

Promoter identification is an important task for evaluating whether a model can distinguish promoter from non-promoter sequences directly from genomic DNA sequences (Zeng et al. 2009). To this end, we constructed six promoter classification tasks based on EPD-annotated zebrafish promoters (Dreos et al. 2015) (see Methods), comparing two input lengths, namely 300 bp and 1 kb upstream of the transcription start site (TSS), and further dividing them into three subsets: Promoter, Promoter (TATA), and Promoter (non-TATA) (Table 1). Among these, the 300-bp sequences mainly correspond to the core promoter region and more concentratively contain local signals such as the TATA box, Initiator, and their flanking sequences, whereas the 1-kb sequences further incorporate a broader proximal promoter context that may include additional cis-regulatory elements, base-composition features, and more complex regulatory background. Therefore, this group of tasks was used not only to compare the model’s ability to recognize core promoter signals, but also to test whether it could still stably distinguish promoter from non-promoter sequences after context expansion.

Overall, all four FishNALM models remained in the top tier across the six promoter prediction tasks and showed good stability between the 300-bp and 1-kb input settings (Fig. 2c). Specifically, FishNALM-8L achieved the highest MCC on prom_300_all, prom_1k_all, prom_1k_non-TATA and prom_1k_TATA, reaching 0.810, 0.892, 0.878 and 0.880, respectively, whereas FishNALM-20L and FishNALM-20 achieved the best results on prom_300_non-TATA and prom_300_TATA, with MCC values of 0.819 and 0.794, respectively. More importantly, when the input length was extended from 300 bp to 1 kb, FishNALM did not show evident destabilization; instead, it exhibited consistent performance gains across all three promoter subsets. For example, FishNALM-8L showed MCC increases of 0.082, 0.074 and 0.106 on the all, non-TATA and TATA subsets, respectively, with an average improvement of 0.087; FishNALM-20L likewise improved by 0.067, 0.059 and 0.076, respectively. By contrast, most general-purpose baseline models were more sensitive to context expansion, and longer sequences did not translate into stable performance gains. For instance, the MCC of DNABERT-1 decreased by 0.342, 0.256 and 0.323 across the corresponding three subsets, whereas the average change for DNABERT-2 was close to zero. When averaged across all six promoter tasks, FishNALM-8L and FishNALM-20L achieved mean MCC values of 0.840 and 0.837, respectively, both substantially higher than that of the strongest general-purpose baseline, DNABERT-2 (0.746). These results indicate that the advantage of FishNALM does not depend on any single fixed input length, but rather on its ability to more effectively integrate local core-promoter patterns with complementary information in longer proximal contexts, thereby maintaining stable and strong discriminative performance across different promoter types and context scales.

#### Splice-site prediction and cross-species comparison

Splice-site prediction is an important task for evaluating whether a model can recognize genomic functional boundary signals, because donor and acceptor sites depend not only on the canonical GT/AG splicing motifs, but are also jointly influenced by their surrounding sequence context (Jaganathan et al. 2019). Compared with tasks such as promoter or histone modification prediction, splice-site prediction more directly reflects the model’s ability to learn sequence rules related to gene structure. To this end, we constructed a multi-species splice-site dataset based on five fish genomes with relatively complete annotation information (see Methods), and defined three task types: acceptor, donor, and both (Table 1).

On this benchmark built from a multi-species fish collection, the FishNALM family consistently remained in a high-performance range across all three splice-site prediction tasks (Fig. 2d). FishNALM-20L achieved MCC values of 0.964, 0.975 and 0.983 on the acceptor, donor and both tasks, respectively, whereas FishNALM-8L reached 0.963, 0.981 and 0.984, placing both models among the top-performing group. Overall, model performance was more dispersed for the acceptor task, with MCC values ranging from 0.815 to 0.977, whereas the donor and both tasks were more tightly concentrated in the high-MCC range, suggesting that acceptor prediction is relatively more challenging. Notably, although the performance advantage of FishNALM on splice-site tasks was less pronounced than that observed for chromatin-related tasks, multiple FishNALM variants remained consistently stable across all three splice categories, indicating good adaptability to different splice-site prediction settings. By contrast, the strongest general-purpose baseline, NT_v2-500m, achieved the highest MCC values on splice_acceptor and splice_donor, reaching 0.977 and 0.985, respectively. On the splice_all task, FishNALM-8L achieved an MCC of 0.984, essentially matching NT_v2-500m at 0.984. Thus, the splice-site tasks do not indicate an absolute dominance of FishNALM over all baselines, but rather a pattern of consistently near-optimal and stable performance across different splice categories.

However, training and testing only within the dataset constructed from these five species can reflect model performance only under relatively similar data distributions and is still insufficient for a rigorous assessment of cross-species transferability. To address this, we further constructed an independent splice-site test set covering 15 fish species (see Methods) to more directly evaluate model generalization across a broader fish background (Fig. 2e; Supplementary Fig. 3; Supplementary Table 7). Based on this more challenging cross-species test, we selected FishNALM-20L and the strongest general-purpose baseline, NT_v2-500m, for species-by-species comparison (Fig. 2e). The results showed that, for most species, the points remained close to the diagonal, indicating that FishNALM-20L generally maintained a performance level comparable to that of the strongest general-purpose model in cross-species splice prediction. However, in terms of the average cross-species results, NT_v2-500m still held a slight advantage, with mean MCC values of 0.976, 0.987 and 0.984 for the acceptor, donor and both tasks, respectively, compared with 0.972, 0.977 and 0.976 for FishNALM-20L. At the same time, FishNALM-20L was not inferior in all species: it outperformed NT_v2-500m in four species for the acceptor task, one species for the donor task and three species for the both task. Species-by-species comparisons for the other FishNALM variants against the general-purpose models are shown in Supplementary Fig. 3 and Supplementary Table 7. Overall, these results indicate that, for splice-site prediction, which involves relatively conserved gene-structural rules, FishNALM is characterized mainly by stable and competitive cross-species generalization, rather than by the more pronounced advantage observed in chromatin-related tasks.

### Representation and interpretability analyses of FishNALM

To further dissect the representational structure of FishNALM and its biological relevance, we performed interpretability analyses of the model from three perspectives: embedding space, attention patterns, and attribution results (Fig. 3). By integrating evidence from pretrained representations and downstream task models, we sought to characterize how FishNALM models genomic sequences at different levels, including global organization, internal response patterns, and the local basis of its predictions, and thereby assess the biological significance of the representations it has learned.

**Fig. 3.**
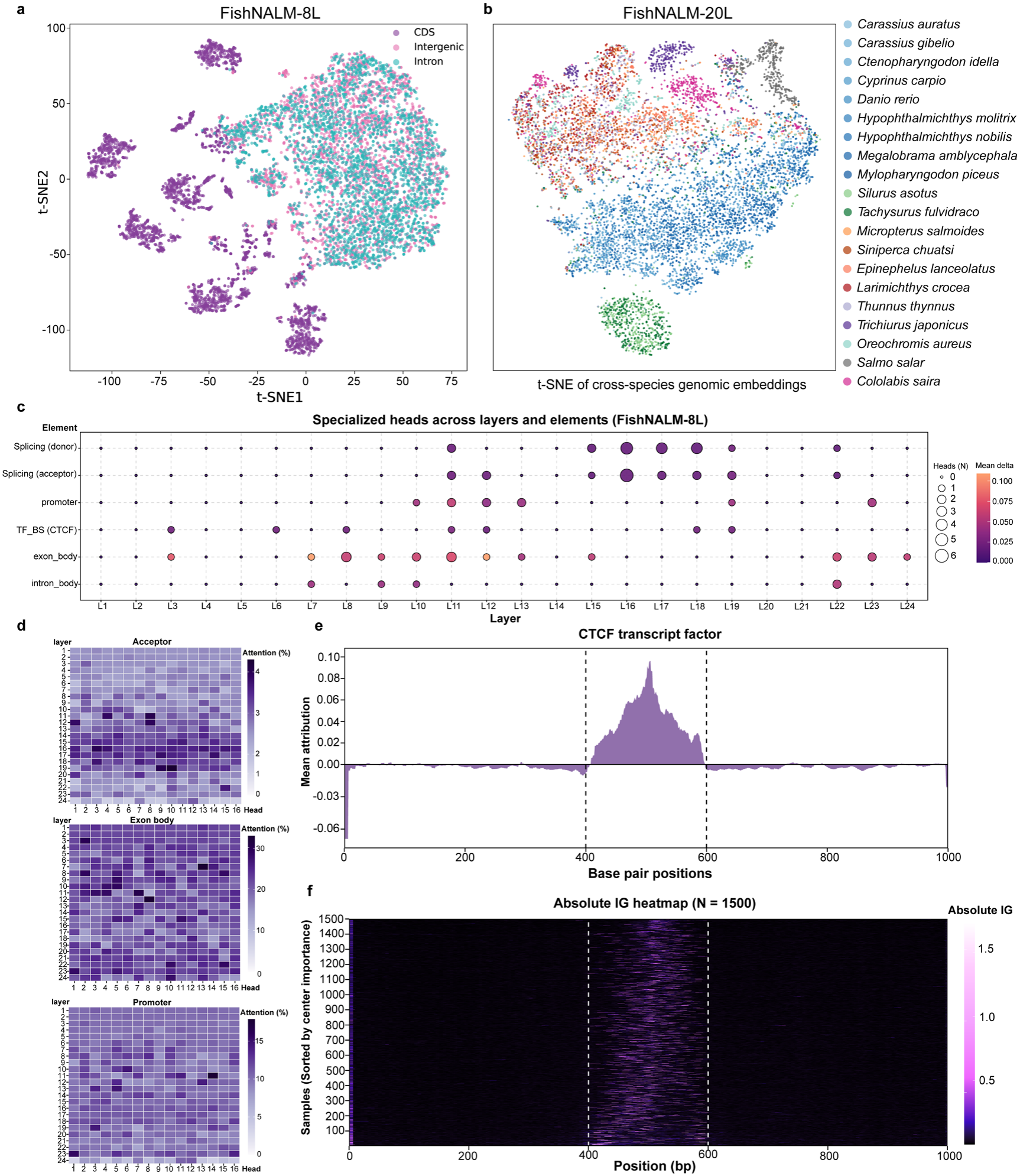
| Representation, attention specialization and attribution patterns of FishNALM. a, Visualization of the embedding space of genomic functional regions. Different functional regions, including CDS, introns and intergenic regions, showed partial separation in the embedding space under the unsupervised setting. b, Cross-species visualization of sequence embeddings. Sequences from different fish species formed distinct clusters in the embedding space. c, Distribution of specialized attention heads across layers for different functional elements. Dot size indicates the number of specialized heads, and color indicates the enrichment strength relative to the background proportion (delta). Different elements showed distinct layer-wise enrichment patterns. d, Layer-by-head attention heatmaps for representative elements, including exon body, acceptor and promoter, showing differences in response patterns across layers and attention heads. e, Mean attribution profile aligned to the centers of transcription factor binding sites (CTCF peaks). Positive attribution was mainly concentrated in the central core region, whereas the flanking sequences showed overall lower or slightly negative contributions. f, Heatmap of absolute integrated gradients attribution for individual sequences (N = 1,500), aligned by CTCF peak centers, showing that attribution signals were consistently concentrated in the core region across samples.

#### Embedding space of genome-wide sequences

To examine whether the representations formed by FishNALM during pretraining could spontaneously encode organizational features of genome-wide sequences, we extracted embedding representations from different sequence segments of the pretrained models and visualized them using dimensionality reduction methods (Linderman et al. 2019). We observed that, in the embedding distributions of different functional genomic regions in zebrafish, CDS, intronic, and intergenic regions showed varying degrees of separation (Fig. 3a; Supplementary Fig. 4). Among them, CDS regions formed a relatively clear and largely distinct cluster, whereas intronic and intergenic regions showed more pronounced overlap. These results indicate that, even in the absence of explicit supervision, FishNALM was already able to spontaneously capture differences in sequence composition among distinct functional regions. By comparison, coding regions are jointly shaped by codon structure, reading-frame constraints, and stronger evolutionary conservation, and therefore are more likely to form stable and compact representations, whereas intronic and intergenic regions both belong to the noncoding background and have more continuous compositional characteristics, resulting in weaker separation in low-dimensional space (Lin et al. 2011; Karollus et al. 2024). In addition, when UTRs were included in the analysis, the 5′UTR still showed a certain clustering tendency, whereas more substantial overlap was observed among the 3′UTR, intronic, and intergenic regions (Supplementary Fig. 5).

We further examined the distribution of genome-wide sequence fragments from different fish species in the embedding space (Fig. 3b). We found that sequence representations from different species were not completely intermixed, but instead exhibited a certain degree of grouping structure. Some species formed relatively compact local clusters, whereas others appeared as more continuous distributions across neighboring regions. This suggests that the representations learned by FishNALM not only preserve information related to local functional regions, but also encode larger-scale species-composition features. Importantly, this cross-species distribution does not represent a simple discrete partition, but is closer to a continuous representational geometry, in which sequences remain broadly comparable within a shared fish genomic background while still retaining species-specific shifts. Taken together, Fig. 3a and Fig. 3b indicate that the pretrained representations of FishNALM simultaneously carry information on both functional-region differentiation and species-level variation, thereby providing a representational basis for sequence recognition and cross-species generalization in downstream tasks.

#### Attention-driven analysis of genomic elements

After the embedding space revealed the global representational structure, we further examined the model’s internal response patterns to different functional elements from the perspective of the attention mechanism (Vig et al. 2020). To this end, we quantified, across different layers and attention heads, the proportion of attention directed to donor sites, acceptor sites, promoters, transcription factor binding sites (CTCF), exon bodies, and intron bodies, and compared these values with the corresponding background proportions of these elements in the sequence, in order to identify attention heads showing preferential bias toward specific elements (Fig. 3c; a schematic overview of the analysis workflow is provided in Supplementary Fig. 6). Overall, attention in FishNALM was not uniformly distributed across all layers and heads, but instead exhibited clear functional differentiation (Supplementary Fig. 7; Supplementary Table 9). Taking FishNALM-8L, shown in the main text, as an example, 19 and 18 specialized heads were identified for donor and acceptor sites, accounting for 4.948% and 4.688% of all attention heads, respectively. Both showed a peak layer at L15, with mean delta values of 0.0178 and 0.0192, indicating that the model had formed a relatively coherent internal response organization in the middle-to-late layers for splice-related boundary signals. By contrast, although exon body was also associated with 19 specialized heads, its mean delta and max delta reached 0.0675 and 0.1089, respectively, substantially higher than those of splice-boundary signals, and its responses extended across multiple middle-to-late layers, suggesting a broader and stronger attention bias toward exon body. The patterns for promoter and transcription factor binding sites (CTCF) were comparatively sparser: in FishNALM-8L, only 10 and 7 specialized heads were detected for promoter and CTCF, accounting for 2.604% and 1.823% of all heads, respectively. The peak layer for promoter was L10, whereas CTCF was also concentrated mainly around the middle layers. Intron body, by contrast, showed only 5 specialized heads, with a peak layer at the later L21. These results indicate that the model does not rely on a shared attention organization for different functional elements, but instead develops element-specific preferences with clear hierarchical differences across layers.

This trend is illustrated more intuitively in the layer-by-head heatmaps for individual elements (Fig. 3d). Taking exon body, acceptor, and promoter as examples, different elements displayed clearly distinct attention landscapes. Exon bodies showed strong signals across multiple layers and multiple heads, reflecting a broader distribution of high responses. In contrast, the high responses for acceptor sites were concentrated in a smaller number of heads in the middle-to-late layers, indicating stronger local specificity. Promoter-related attention enhancement lay between these two patterns, showing both specific hotspots and a certain degree of dispersed response. Thus, inter-element differences are reflected not only in the presence or absence of specialized heads, but also in the strength of enrichment and in how it is distributed across the hierarchical structure of layers. The layer-by-head delta heatmaps for the other FishNALM models are shown in Supplementary Figs. 8–13. Although the exact hotspot locations and enrichment strengths varied across models and elements, these results collectively revealed a consistent pattern of element-specific responses and further support the conclusion that FishNALM develops hierarchically organized response patterns to functional elements in natural genomic contexts.

#### Local attribution reveals the basis of model discrimination

The embedding space and attention patterns respectively revealed features of the pretrained FishNALM models at the levels of global representation and internal response, but they still could not directly answer which local sequence positions the model actually relied on during specific downstream predictions. To address this, we further turned to the fine-tuned task models and performed attribution analysis using Integrated Gradients (Sundararajan et al. 2017). Using the transcription factor binding-site task (CTCF) as a representative example, we constructed input sequences based on summit-aligned ChIP-seq peaks, in which the central 200 bp was defined as the target core region and further extended on both sides to form a 1-kb input window. We then randomly selected 1,500 sequences from the test set for attribution analysis to examine the contribution of different positions to the final prediction (Fig. 3e,f). From the summit-aligned average attribution curve, positive contributions were found to be mainly concentrated in the central peak region, whereas the flanking sequences overall showed lower contributions or a weakly negative background (Fig. 3e). This indicates that the fine-tuned FishNALM does not rely on a uniform contribution from the entire input sequence, but instead depends primarily on key signals provided by the central local region. Furthermore, in the sample-level attribution heatmap, high-contribution signals were likewise observed to stably cluster within the central window, showing a consistent pattern of spatial concentration across different samples (Fig. 3f). Although the exact high-scoring positions and attribution magnitudes varied somewhat among sequences, the major positive attributions were generally confined to the vicinity of the core region rather than broadly diffusing into the distal background. These results suggest that, during task-specific discrimination, FishNALM does not learn a loose or diffuse contextual preference, but is instead able to further concentrate key information into a limited local sequence region.

Overall, FishNALM does not learn sequence patterns at only a single level, but rather forms a progressively organized representational structure ranging from global representations to element-level responses and finally to local discriminative evidence. The pretrained embeddings capture the broad functional organization, the attention layers further differentiate element-specific internal responses, and the attribution results from fine-tuned tasks show that the key information driving prediction ultimately converges on a limited local core region.

### Zero-shot evaluation of mutation effects by FishNALM

We further evaluated the potential of FishNALM for zero-shot mutation effect prediction, namely, estimating the potential impact of a variant without any supervised training on mutation effect labels and relying solely on the representational difference between the reference sequence (REF) and the alternative sequence (ALT) generated by the pretrained model. Specifically, we constructed 3-kb sequence windows centered on each mutation site, fed the REF and ALT sequences separately into pretrained FishNALM, extracted their sequence representations, and used the cosine similarity between the two embeddings as the zero-shot score (Fig. 4a). Under this framework, a lower cosine similarity indicates a larger change in sequence representation before and after mutation (Wang et al. 2026; Tang et al. 2024), thereby suggesting that the mutation may have a stronger functional perturbation effect. Based on this rationale, we systematically examined the ability of FishNALM to capture the functional consequences of mutations from three perspectives: synthetically constructed mutations, real annotated SNPs, and validation using population variant frequencies.

**Fig. 4.**
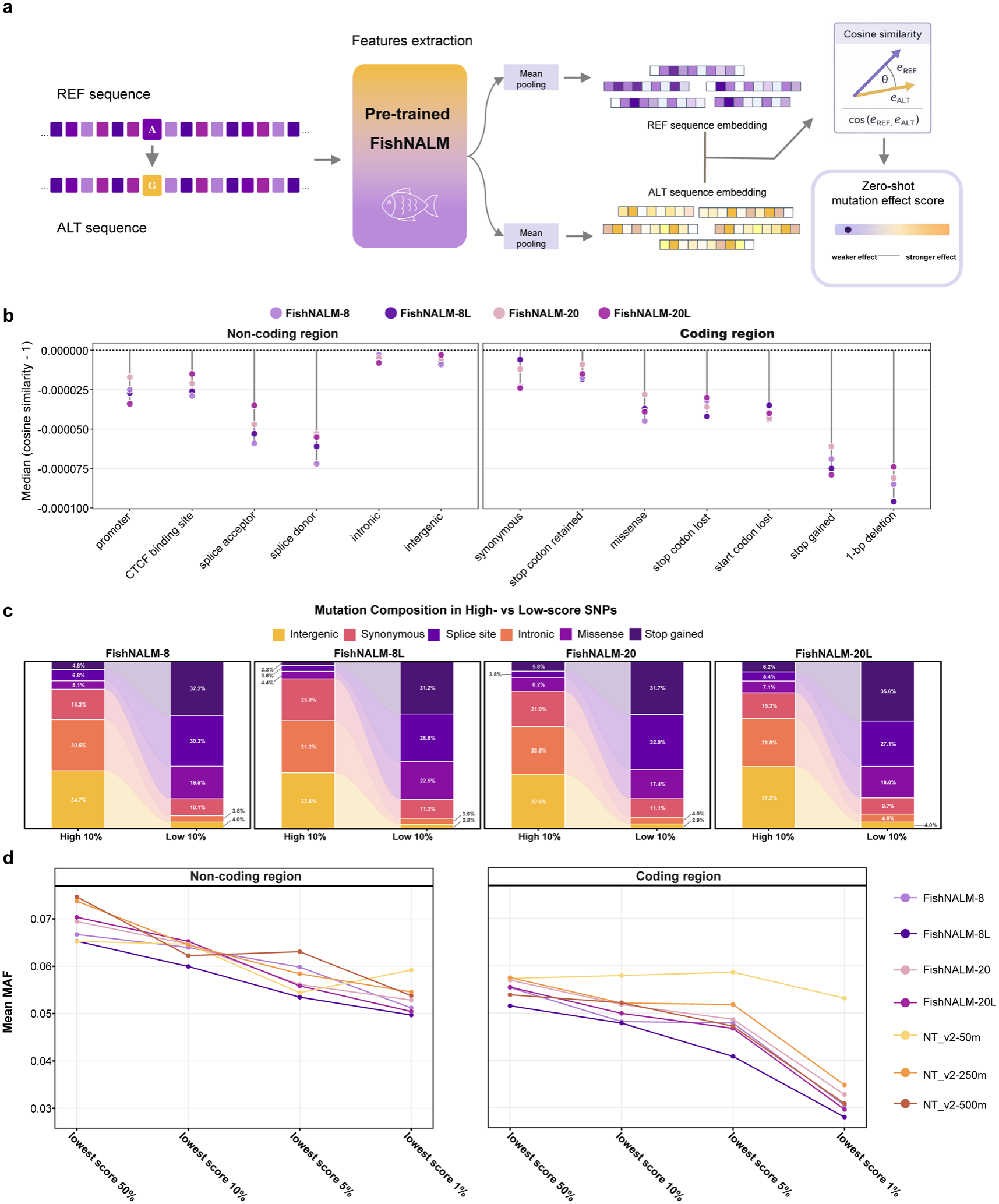
| Zero-shot mutation effect evaluation of FishNALM. a, Schematic of the zero-shot mutation effect scoring workflow. For each mutation, 3-kb windows centered on the variant were constructed for the reference (REF) and alternate (ALT) sequences. Both sequences were input into the pretrained FishNALM model to extract sequence representations, which were mean-pooled to obtain sequence embeddings. Cosine similarity between the REF and ALT embeddings was used as the zero-shot mutation effect score. b, Median zero-shot scores of FishNALM-8, FishNALM-8L, FishNALM-20 and FishNALM-20L on the synthetic mutation set. Noncoding mutations are shown on the left and coding mutations on the right. The y axis indicates median (cosine similarity − 1). c, Comparison of category composition between the high-scoring and low-scoring groups of real zebrafish SNPs across the four FishNALM models. The proportions of six SNP categories— intergenic, intronic, synonymous, missense, splice site and stop gained—are shown for the high 10% and low 10% score groups. d, Comparison of mean minor allele frequency (MAF) on population SNP data between the FishNALM family and Nucleotide Transformer models. Mean MAF was calculated for the lowest-scoring 50%, 10%, 5% and 1% of variants in noncoding and coding regions, respectively.

We first constructed multiple classes of synthetic mutation datasets under a unified framework to test whether FishNALM could distinguish variants with different functional backgrounds and consequences solely on the basis of sequence context. For scenarios including promoters, CTCF binding sites, splice sites, introns, intergenic regions and coding-region variants with different consequences, we generated 5,000 mutation events for each category within 3-kb windows and compared them using the same scoring pipeline. Overall, the zero-shot scores produced by the FishNALM models showed a consistent trend with the biological severity of the mutations (Fig. 4b). Intronic and intergenic mutations yielded scores closer to zero, with median values across the four models ranging only from −0.000003 to −0.000009 and from −0.000003 to −0.000008, respectively, suggesting that these variants imposed relatively weak perturbations on the overall sequence representation. Mutations in promoters and CTCF binding sites fell at an intermediate level. By contrast, events more likely to disrupt transcriptional regulation or coding integrity, including splice acceptor (−0.000035 to −0.000059), splice donor (−0.000053 to −0.000072), missense (−0.000028 to −0.000045), stop-gained (−0.000061 to −0.000079) and 1-bp deletion (−0.000074 to −0.000096) mutations, generally received lower scores, indicating that the model produced stronger responses to variants with potentially greater functional impact. In particular, within coding regions, mutations expected to more strongly alter protein-coding outcomes were overall shifted toward the lower-score range. Together, these results suggest that the pretrained representations learned by FishNALM may capture sequence features related to the potential functional consequences of mutations.

On this basis, we further collected real zebrafish SNPs from Ensembl (Dyer et al. 2025) and examined the zero-shot performance of the model on naturally occurring variants from different functional categories. To avoid confounding caused by differences in category size, we sampled 800 SNPs from each annotation category and likewise constructed 3-kb windows for scoring. Because each category contributed the same initial proportion to the input set (16.7%), compositional differences between the highest-scoring and lowest-scoring 10% of variants could directly reflect the bias of different functional categories along the score ranking (Fig. 4c). The results showed that the high 10% was dominated by intergenic, intronic and synonymous variants, which are expected to have weaker effects, and together accounted for 81.3%–89.8% across the four FishNALM models. By contrast, the low 10% shifted markedly toward categories with potentially stronger functional consequences, namely missense, splice-site and stop-gained variants, which together accounted for 81.5%–82.3%. Taking FishNALM-8L as an example, intergenic, intronic and synonymous variants accounted for 33.6%, 31.2% and 25.0% of the high 10%, respectively, all above the background level of 16.7%; in the low 10%, the proportions of stop-gained, splice-site and missense variants increased to 31.3%, 28.6% and 22.5%, respectively. In other words, the zero-shot scores learned by FishNALM are not only effective in idealized synthetic settings, but can also generalize to real zebrafish variant data, shifting variants with expected weaker effects toward the high-score end while preferentially ranking variants more likely to have biological impact into the low-score end, thereby further supporting the functional interpretability of its zero-shot scores.

Next, to further test in a real population-genetic context whether these low-scoring variants are more closely associated with rare variants under negative selection, we validated the results using SNP data from a published zebrafish population resequencing study (Suurväli et al. 2020). Based on this population SNP dataset, we performed proportional stratified sampling according to the empirical distribution of minor allele frequency (MAF) and constructed 120,000 3-kb SNP events. Because potentially deleterious variants are more likely to be subject to purifying selection and are therefore typically maintained at lower frequencies in populations (Nagasaki et al. 2015; Quintana-Murci 2016), we compared FishNALM with the representative multispecies DNA language model Nucleotide Transformer (Dalla-Torre et al. 2025) in terms of the mean MAF of the low-scoring variant sets identified by each model (Fig. 4d). Specifically, within coding and noncoding regions separately, we ranked variants from low to high according to their zero-shot scores and examined the mean MAF of the bottom 50%, 10%, 5% and 1% variant sets. The results showed that the FishNALM family exhibited a clear and consistent trend in both coding and noncoding regions: as the selection threshold became increasingly stringent, the mean MAF of the candidate sets continued to decrease, indicating that the model scores could preferentially pinpoint rarer variants in real population data. Taking the best-performing FishNALM-8L as an example, in coding regions, the mean MAF values for the bottom 50%, 10%, 5% and 1% sets were 0.0515, 0.0479, 0.0409 and 0.0281, respectively; in noncoding regions, the corresponding values were 0.0653, 0.0600, 0.0535 and 0.0497, again showing a progressive decline as the percentile threshold became more stringent. By contrast, the strong baseline NT_v2-500m yielded mean MAF values of 0.0539, 0.0522, 0.0472 and 0.0309 at the corresponding quantiles in coding regions, and 0.0746, 0.0622, 0.0631 and 0.0538 in noncoding regions; notably, for the bottom 1% set, FishNALM-8L produced lower mean MAF values in both coding and noncoding regions. Taken together, these results, spanning synthetic mutations, real annotated SNPs and population-frequency validation, indicate that the pretrained representations learned by FishNALM can not only capture biological signals related to the functional consequences of mutations in a completely zero-shot setting, but also prioritize potentially functionally important variants in the absence of supervised labels, highlighting its promise as a useful tool for functional variant interpretation and candidate causal mutation prioritization in fish genomes.

## DISCUSSION

In this study, we developed FishNALM, a dedicated DNA foundation model for fish genomes, with the aim of filling the longstanding gap in lineage-specific foundation models for fish genomics and exploring whether fish-specific pretraining can more effectively capture regulatory grammar and functional-variant signals in fish genomes. FishNALM adopts a tokenization strategy better suited for modeling fish genomic sequences to learn representations of DNA fragments (Fig. 1b), thereby enabling the model to more fully encounter the characteristic sequence composition and regulatory background of fish genomes during pretraining. Based on the systematic comparison on the FishGUE benchmark (Table 1), we found that FishNALM, which was pretrained with a fish-genome-centered strategy, overall outperformed multiple representative general-purpose models (Fig. 2a), and this advantage extended across diverse task categories, including chromatin-related regulation, promoter identification, and splice-site prediction. Particularly notably, even without an advantage in parameter scale, FishNALM still stably surpassed several larger general-purpose models. For fish DNA language models, this advantage does not simply arise from making the model larger, but rather from more fully exposing the model during pretraining to the authentic genomic composition, regulatory background, and sequence constraints of fish genomes, thereby enabling it to learn sequence representations that are more closely aligned with the biological characteristics of the target lineage.

From the internal comparison within the model family, FishNALM-8L and FishNALM-20L represent two distinct pretraining strategies, namely, a focus on closely related lineages and a broader coverage of fish diversity, respectively (Fig. 1a). Our results show that both can achieve performance superior to that of general-purpose models (Supplementary Table 6), but their contributions are not entirely the same. The former achieved the highest overall average MCC on the predominantly zebrafish-based benchmark, suggesting that when target tasks are phylogenetically closer to the training lineage, data from closely related species may be more advantageous for learning fine-grained and transferable local regulatory patterns. The latter, by contrast, remained stably competitive in the cross-species splicing tests, indicating that broader fish diversity helps expand the generalization boundary of the model. These findings suggest that the value of training species depends not only on their number, but also on phylogenetic distance, differences in sequence composition, and their degree of match to the target tasks. In other words, for fish DNA language models, the optimal pretraining corpus does not necessarily arise from simply stacking more species, but may instead depend on how well the balance is struck between phylogenetic proximity and representational diversity.

The advantage of FishNALM in chromatin-related tasks is particularly noteworthy. Histone modifications and transcription factor binding sites are not merely motif-classification problems (Slattery et al. 2014); rather, they are often jointly determined by local sequence patterns, neighboring base composition, and more complex developmental regulatory contexts (Calo and Wysocka 2013). FishNALM consistently ranked in the top performance range across all five histone modification tasks and three TF binding-site tasks (Fig. 2b), suggesting that what it captures is not limited to easily recognizable short local motifs, but extends to more composite regulatory signals associated with fish development and chromatin states. By contrast, from the promoter tasks, we found that longer context does not automatically translate into better performance, whereas FishNALM maintained high and stable performance under both the 300-bp and 1-kb input settings (Fig. 2c). This indicates that it is better able to strike a balance between local core signals and additional background sequence, rather than being diluted by irrelevant background as the input becomes longer. This property is particularly important for promoter identification in fish, because although proximal regulatory regions contain additional information, they are also more prone to introducing noise. The length robustness of FishNALM in this task suggests that its pretrained representations are not effective only for a fixed window size, but instead possess a certain degree of contextual adaptability.

Compared with the chromatin-related and promoter tasks, the results of FishNALM on cross-species splice prediction revealed another layer of meaning. FishNALM maintained high overall performance on the splice-site tasks constructed from five species and showed no evident destabilization across the acceptor, donor and both categories (Fig. 2d). When the evaluation was further extended to an independent test across 15 species, FishNALM-20L remained broadly comparable to the strongest general-purpose baseline, NT_v2-500m, in most species, although the latter still held a slight advantage in the cross-species average across all three task categories (Fig. 2e). This result is itself informative, because splice-boundary signals are relatively conserved across vertebrates (Schwartz et al. 2008; Sheth et al. 2006), and general-purpose models are already able to learn their core sequence rules reasonably well. In this context, the value of FishNALM in splice-site prediction lies less in showing a more pronounced overall lead, as observed for chromatin-related tasks, and more in its ability to maintain consistently near-optimal and stable performance across different splice categories and broader fish backgrounds, while also showing better adaptation in some species. This further suggests that the benefits of taxon-specific pretraining are clearly task dependent: for tasks that rely more heavily on lineage-specific regulatory background and composite cis-regulatory grammar, the advantage of FishNALM is more readily reflected in overall performance gains; by contrast, for tasks that depend more on broadly conserved boundary rules, its benefits are manifested more in robustness and species adaptability than in absolute performance margins.

Beyond downstream performance, our representation and interpretability analyses further indicate that what FishNALM learns is not merely a set of black-box features serving a classifier. In the embedding space, CDS, intronic, and intergenic regions showed varying degrees of separation (Fig. 3a), indicating that the model had already spontaneously captured compositional differences among genome-wide functional regions during unsupervised pretraining. Meanwhile, sequence fragments from different fish species also exhibited a certain degree of grouping (Fig. 3b), suggesting that this representation does not erase interspecies differences, but instead preserves species-specific shifts within a shared representational space. Furthermore, the attention analysis showed that different functional elements do not share the same type of internal response pattern (Fig. 3c; Supplementary Fig. 7). Donor and acceptor sites formed relatively concentrated enrichment patterns in the middle-to-late layers, whereas promoters, transcription factor binding sites (CTCF), exon bodies, and intron bodies displayed distinct hierarchical distributions. Integrated Gradients analysis further showed that, during specific discrimination tasks, fine-tuned FishNALM relied primarily on key signals from the central local region rather than on diffuse preferences across the entire sequence (Fig. 3e, f). Taken together, these results indicate that the internal structure of FishNALM exhibits hierarchical consistency, ranging from global representations to element-specific responses and finally to local discriminative evidence. This suggests that FishNALM learns sequence representations with biologically meaningful organization, rather than merely completing tasks by exploiting shortcuts in the data distribution.

We further demonstrate that the pretrained representations learned by FishNALM are not only useful for supervised tasks, but can also directly support zero-shot mutation effect evaluation. In the synthetically constructed mutation sets, intronic and intergenic mutations yielded scores closer to neutrality, whereas events more likely to disrupt function, including splice donor/acceptor, missense, stop-gained, and 1-bp deletion mutations, systematically fell into the low-score range (Fig. 4b). In real zebrafish SNP data, the low-score group was clearly enriched for categories with stronger functional consequences, such as missense, splice-site, and stop-gained variants (Fig. 4c). In population SNP data, the lowest-scoring variant sets corresponded to lower mean MAF values, and this trend was observed in both coding and noncoding regions (Fig. 4d). Together, these results indicate that, even without any supervised labels for mutation effects, FishNALM has already learned sequence signals related to the potential functional consequences of variants during pretraining. This is particularly important for fish systems, where functional annotation remains limited, because it implies that the model is not only a downstream predictor, but can also serve as a prioritization tool for candidate functional variants, helping narrow the search space in large-scale population variation data.

Although the present study has shown that FishNALM can learn functionally relevant signals from fish genomes across multiple tasks and exhibits stable cross-species generalization ability, the availability of fish functional genomics data remains markedly uneven. Beyond zebrafish, other fish species still have relatively limited multi-omics datasets, functional annotations, and high-quality benchmark tasks. As a result, the current systematic evaluation of the model cannot yet fully cover a broader range of fish lineages and biological contexts. With the continued accumulation of genomic, epigenomic, and transcriptional regulatory data from additional non-model fish species, FishGUE can be further expanded in terms of species coverage, task diversity, and data layers, thereby enabling a more comprehensive assessment of the generalization performance and application potential of FishNALM in complex fish systems. Based on our results, we believe that developing foundation models for fish genomes that combine precise modeling of local regulatory signals with the capacity to capture long-range sequence representations will be a promising direction for future research. As relevant data resources continue to grow, FishNALM, together with its accompanying benchmark and analytical framework, is expected to have broader value in fish functional genomics, functional variant interpretation, and molecular breeding.

## METHODS

### Pretraining datasets

#### Sources of pretraining genomes

The pretraining datasets for FishNALM were constructed from fish reference genomes downloaded from NCBI (https://www.ncbi.nlm.nih.gov/). According to the model training configuration, we compiled two tiers of pretraining genome collections. The first was a core dataset consisting of 8 representative cyprinid genomes for pretraining FishNALM-8. The second extended this collection to 20 fish genomes for pretraining FishNALM-20. The species names, assembly accession numbers, data sources, and processed genome sizes of all genomes are listed in Supplementary Table 2. After retaining only the primary chromosomes, the total lengths of the 8-genome and 20-genome collections were approximately 9.06 Gb and 21.13 Gb, respectively.

#### Fish genome processing and construction of the pretraining corpus

After obtaining the raw genomic FASTA files, we first performed standardized processing of the fish genomes (Supplementary Fig. 1). Specifically, organellar genomes and other non-primary chromosomal sequences were removed, and all characters other than A, T, C and G were uniformly replaced with N. The genomes were then segmented into 3,000-bp windows across the whole genome, and for each window, the corresponding index information and sequence file were generated. For each window, we further calculated the proportions of repetitive sequences and N bases to assess window complexity and the quality of effective sequence available for pretraining.

To reduce the impact of interspecies differences in genome size and repetitive-sequence content on the distribution of the training set, we further performed stratified sampling according to the proportion of repetitive sequences in each window. Specifically, all 3-kb windows were divided into 10 repeat-content intervals. Windows with repeat proportions of 0–0.1 were all retained. Windows with repeat proportions of 0.1–0.2 were sampled according to the cross-species average number of windows. For the remaining intervals, a defined proportion of windows was retained based on the minimum number of windows across species in each interval. Specifically, 70%, 50%, 40%, 30%, 20%, 10%, 10% and 10% of the windows were retained for the 0.2–0.3, 0.3–0.4, 0.4–0.5, 0.5–0.6, 0.6–0.7, 0.7–0.8, 0.8–0.9 and 0.9–1.0 intervals, respectively. The distribution of windows across repeat-content intervals for each species is shown in Supplementary Table 3, and the detailed sampling rules are provided in Supplementary Table 4. After these filtering steps, the final amounts of data used for pretraining were approximately 3.13 Gb for FishNALM-8 and 7.73 Gb for FishNALM-20. All retained window sequences were then merged into unified pretraining files for subsequent tokenization and model pretraining.

#### Tokenization strategy

To balance stable representation of local sequence patterns with the ability to encode high-frequency fragments of variable length, we adopted a hybrid tokenization strategy combining 6-mer tokenization with byte-pair encoding (BPE) (Sennrich et al. 2016) (Fig. 1b). To train the BPE vocabulary, we first indexed the fish genomic FASTA files used for tokenizer corpus construction and removed nonstandard sequences, including mitochondrial sequences, scaffolds and random fragments, on the basis of contig names and length information, retaining only primary chromosomes longer than 5 Mb. All characters other than A, T, C and G were then uniformly replaced with N, and the chromosomal sequences were split into fixed 1024-bp windows. After calculating the proportion of N bases and lowercase bases in each window, high-quality windows were retained, and a defined number of sequences were uniformly randomly sampled from each chromosome as training samples. All retained sequences were merged, with chromosome identifiers removed and all letters converted to uppercase, to generate the final text corpus for BPE training.

For vocabulary construction, all 4,096 possible 6-mer combinations were used as the basic tokens. On this basis, BPE was further introduced to learn high-frequency variable-length subsequence patterns from the training corpus, with only sequences longer than 9 bp considered. The final vocabulary size was 4,863. The current tokenizer configuration also includes special tokens such as <unk>, <pad>, <mask> and <cls>.

### FishNALM architecture and pretraining

#### Model architecture

FishNALM adopts an encoder-only Transformer architecture based on BERT (Devlin et al. 2019) and uses masked language modeling (MLM) as the self-supervised training objective. Input sequences are first converted into discrete token sequences using the 6-mer + BPE hybrid tokenization strategy described above, and are then fed into the model for contextual representation learning. According to the model configuration, FishNALM uses a vocabulary of 4,863 tokens and a maximum input length of 512 tokens. Overall, the model inherits the bidirectional encoding framework of BERT, while adapting the positional representation and attention computation schemes for modeling fish genomic sequences.

At the input level, FishNALM takes DNA token sequences encoded by the 6-mer + BPE hybrid tokenizer, with a vocabulary size of 4,863. The maximum input length is set to 512 tokens, which can cover DNA sequence windows at the ∼3-kb scale and is consistent with the sequence lengths used in both the pretraining corpus and downstream tasks in this study. The base models, FishNALM-8 and FishNALM-20, use 12 Transformer encoder layers, a hidden size of 768, 12 attention heads and a feed-forward dimension of 3,072. The larger models, FishNALM-8L and FishNALM-20L, use 24 Transformer encoder layers, a hidden size of 1,024, 16 attention heads and a feed-forward dimension of 4,096. For both model classes, the dropout rate is set to 0.1 and the activation function is GELU. In implementation, FishNALM retains the core structure of BertForMaskedLM, while modifying the positional encoding scheme. The configuration indicates that the model uses an ALiBi-style positional bias (Press et al. 2021) and performs attention computation with FlashAttention-2 (Dao 2023) to improve computational efficiency during both training and inference.

#### Pretraining strategy

FishNALM was pretrained in a self-supervised manner using the MLM objective. At each training step, a batch of fixed-length token sequences was sampled from the preconstructed fish genomic training corpus, with a unified input length of 512 tokens. The models were trained from scratch and run in a distributed environment. The base and large architectures used different per-device batch sizes: 256 for the base models and 128 for the large models (Supplementary Table 1). Both model classes used gradient accumulation over four steps. Training was conducted on four NVIDIA A100-SXM4-80GB GPUs with bf16 mixed precision enabled. Under these settings, the effective batch sizes were 4,096 sequences for the base models and 2,048 sequences for the large models, corresponding to approximately 2.10 × 10^6^ and 1.05 × 10^6^ tokens processed per parameter update, respectively.

For optimization, both model classes used an initial learning rate of 1 × 10^-4^ with a warmup ratio of 0.05. Training logs were recorded every 100 steps, model checkpoints were saved every 10,000 steps, and the maximum number of training steps was set to 200,000. The actual training process showed that different FishNALM variants were trained for approximately 1.2 × 10^5^ to 1.7 × 10^5^ steps, and the training loss decreased continuously during pretraining, indicating that the models achieved stable convergence on the fish genomic corpus. Overall, the pretraining procedure of FishNALM was consistent with the framework shown in Fig. 1c.

### Construction of the FishGUE benchmark

FishGUE comprises 17 tasks in total (Table 1), which fall into four categories: histone modification prediction, transcription factor binding site prediction, promoter prediction, and splice-site prediction. Among these, the histone modification, transcription factor binding site, and promoter datasets were all constructed based on *Danio rerio*, whereas the splice-site datasets were compiled from five cyprinid species with available genome annotation files. After sequence extraction, label assignment, and quality control, each dataset was randomly split into training, validation, and test sets at a ratio of 8:1:1. The FishGUE benchmark dataset has been publicly released on Hugging Face (https://huggingface.co/datasets/bioinfoihb/Fish_GUE).

#### Histone modification task sets

Using publicly available zebrafish ChIP–seq peak files downloaded from NCBI GEO, we constructed five histone modification prediction datasets: H3K4me1 (Hickey et al. 2022) (https://www.ncbi.nlm.nih.gov/geo/query/acc.cgi?acc=GSE168360), H3K4me3 (Yang et al. 2020a) (https://www.ncbi.nlm.nih.gov/geo/query/acc.cgi?acc=GSE134055), H3K9me3 (Yang et al. 2020a) (https://www.ncbi.nlm.nih.gov/geo/query/acc.cgi?acc=GSE134055), H3K27ac (Kucinski et al. 2025) (https://www.ncbi.nlm.nih.gov/geo/query/acc.cgi?acc=GSE270319), and H3K27me3 (Hickey et al. 2022) (https://www.ncbi.nlm.nih.gov/geo/query/acc.cgi?acc=GSE168360). For histone marks represented by multiple peak files from different tissues, developmental stages, or experimental replicates, peak regions were first merged to obtain a nonredundant set of positive samples. The chromosome names in the original peak files were then standardized to match the zebrafish reference genome version used for sequence extraction. To improve data quality, peaks were filtered according to the signalValue reported in the peak files, and only regions with sequence lengths not exceeding 2,500 bp were retained. The filtered peak regions were converted into BED format as positive samples, and the corresponding genomic sequences were subsequently extracted from the reference genome.

For each histone mark, negative samples were generated by randomly sampling genomic regions that did not overlap with the positive intervals. The negative windows were matched to the positive samples in length, and approximately 1–2 candidate negative windows were pre-generated for each positive region before final sampling. Each histone mark was treated as an independent classification task.

#### Transcription factor binding site task sets

We constructed three transcription factor binding site prediction datasets based on publicly available ChIP–seq peak data: Pou5f1 (Leichsenring et al. 2013) (https://www.ncbi.nlm.nih.gov/geo/query/acc.cgi?acc=GSE39780), Sox2 (Leichsenring et al. 2013) (https://www.ncbi.nlm.nih.gov/geo/query/acc.cgi?acc=GSE39780), and CTCF (Franke et al. 2021) (https://www.ncbi.nlm.nih.gov/geo/query/acc.cgi?acc=GSE156096). The ChIP–seq peak data for Pou5f1 and Sox2 were downloaded from GSE39780 in NCBI GEO, whereas the CTCF ChIP–seq peak data were downloaded from GSE156096. For each dataset, the raw peak files were first converted into BED format, and chromosome names were standardized to match the reference genome. In cases involving multiple developmental stages or replicate samples, peak intervals were first merged to obtain a nonredundant set of candidate positive samples. The center of each window was then determined according to the peak coordinates, and a fixed-length 800-bp genomic sequence was extracted as a positive sample. For regions shorter than the target length, the window was symmetrically extended on both sides to 800 bp; regions substantially exceeding the target range were excluded to maintain a consistent input length. Negative samples were constructed from genomic regions that did not overlap with positive peak intervals and were matched to the positive samples as closely as possible in terms of sample number, GC content, and repeat content, while also controlling overlap among negative samples and between negative and positive samples. Ultimately, Pou5f1, Sox2, and CTCF were treated as three independent classification tasks.

#### Promoter task sets

The promoter prediction datasets were constructed based on zebrafish promoter annotations downloaded from the Eukaryotic Promoter Database (EPD) (Dreos et al. 2015) (https://epd.expasy.org/epd/zebrafish/zebrafish_database.php?db=zebrafish). According to the promoter motif annotations provided by EPD, promoters were divided into two subsets: TATA-containing and non-TATA. Because the promoter annotation file and the reference genome used different chromosome naming systems, we first standardized them to a consistent naming format before sequence extraction.

Positive samples were obtained by extracting genomic fragments upstream of the annotated transcription start sites (TSSs). We used two sequence lengths: 300 bp, corresponding to the core promoter region, and 1 kb, corresponding to a broader promoter context region. Based on these two sequence lengths and the three promoter subsets (all, TATA, and non-TATA), we constructed a total of six promoter prediction tasks. To avoid incorrectly labeling unannotated but potentially promoter-like regions as negative samples, negative samples were not drawn uniformly at random across the whole genome. Instead, we used the promoter annotation file to define non-promoter regions, ensuring that the sampled background sequences did not overlap with known promoter intervals. These negative sequences were then extracted from the reference genome and paired with the corresponding positive samples to construct classification datasets for each combination of promoter subset and sequence length.

### Splice-site task sets

The splice-site prediction datasets were constructed from genome annotation files downloaded from NCBI. Because some of the initially considered species did not have complete GTF annotations, the final training datasets included only five cyprinid species with available genome assemblies and annotation files (GCF_018340385.1_ASM1834038v1_genomic.gtf; GCF_018812025.1_ASM1881202v1_genomic.gtf; GCF_019924925.1_HZGC01_genomic.gtf; GCF_023724105.1_carGib1.2-hapl.c_genomic.gtf; and GCF_049306965.1_GRCz12tu_genomic.gtf). For each species, we first summarized intron information from the GTF annotations and counted the number of transcripts supporting each intron as a measure of annotation confidence. Only introns supported by more than five transcripts and carrying canonical GT/AG splice signals were retained.

Positive samples were obtained by extracting genomic windows centered on splice junctions. Specifically, for each splice site, 299 bp upstream and 299 bp downstream were extracted to generate a fixed-length 600-bp window. Donor-centered and acceptor-centered windows were extracted separately and used to construct the corresponding positive sample sets. Based on these data, we constructed two binary classification tasks, namely splice donor and splice acceptor prediction. In addition, we combined donor, acceptor, and non-splice background sequences to construct a three-class splice-site prediction task. Negative samples were likewise not sampled uniformly at random across the whole genome, but were instead obtained in a more controlled manner from three types of regions: intergenic regions, genic regions outside annotated transcript regions, and transcribed regions distant from annotated splice sites. To avoid overlap with true splice signals, all candidate negative samples overlapping any annotated splice window were removed. In addition, for background windows located within transcribed regions, a minimum-distance constraint from known splice sites was further imposed. Because motif composition could influence classification performance, the final negative set was further selected from the candidate pool to include, under controlled conditions, both motif-containing and motif-free windows. The resulting labeled sequences were then used to construct the splice-site prediction datasets.

#### Dataset splitting and performance evaluation

For all tasks, after task-specific filtering, the positive and negative sample sequences were integrated and converted into tabular files that could be directly used for model training. Each dataset was then randomly split into training, validation, and test sets at a ratio of 8:1:1. Together, these task-specific datasets constituted the FishGUE benchmark used in this study for downstream model evaluation.

For performance evaluation, Matthews correlation coefficient (MCC) was uniformly adopted as the primary metric throughout this study.

### Fine-tuning strategy

After MLM pretraining of FishNALM, we performed end-to-end supervised fine-tuning on the downstream tasks in FishGUE. Specifically, pretrained checkpoints were used for initialization, and input DNA sequences were encoded using the same tokenizer as in the pretraining stage. All sequences were converted to uppercase and truncated or padded to a maximum length of 512 tokens. For sequence classification tasks, a classification head was added on top of the pretrained backbone, and both the classification layer and all pretrained model parameters were updated jointly. Training was conducted on a server equipped with four NVIDIA GeForce RTX 4090 GPUs, with a global batch size of 1,024. The learning rate was set to 1 × 10^-5, the warmup ratio was set to 0.05, and training was run for 20 epochs with BF16 mixed precision enabled to accelerate computation. Model selection was based on MCC on the validation set, and after training, the checkpoint with the best validation performance was loaded for evaluation on the test set.

### Baseline models

We selected 10 published DNA foundation models as baselines (Supplementary Table 5), including DNABERT-1 (Ji et al. 2021) (https://huggingface.co/zhihan1996/DNA_bert_6), DNABERT-2 (Zhou et al. 2024b) (https://huggingface.co/zhihan1996/DNABERT-2-117M), NT_v1-500m (Dalla-Torre et al. 2025) (https://huggingface.co/InstaDeepAI/nucleotide-transformer-500m-human-ref), NT_v1-2.5b (Dalla-Torre et al. 2025) (https://huggingface.co/InstaDeepAI/nucleotide-transformer-2.5b-multi-species), NT_v2-50m (Dalla-Torre et al. 2025) (https://huggingface.co/InstaDeepAI/nucleotide-transformer-v2-50m-multi-species), NT_v2-250m (Dalla-Torre et al. 2025) (https://huggingface.co/InstaDeepAI/nucleotide-transformer-v2-250m-multi-species), NT_v2-500m (Dalla-Torre et al. 2025) (https://huggingface.co/InstaDeepAI/nucleotide-transformer-v2-500m-multi-species), HyenaDNA (Nguyen et al. 2023) (https://huggingface.co/LongSafari/hyenadna-tiny-1k-seqlen-hf), Caduceus (Schiff et al. 2024) (https://huggingface.co/kuleshov-group/caduceus-ps_seqlen-131k_d_model-256_n_layer-16), and Evo2-7b (Brixi et al. 2026) (https://huggingface.co/arcinstitute/evo2_7b). DNABERT-1 and DNABERT-2 represent the early and improved generations of BERT-based DNA pretraining models, respectively, with DNABERT-2 further extending pretraining to multispecies genomes. The NT series represents a typical class of multispecies Transformer-based genomic foundation models, and we therefore included multiple parameter scales from both NT v1 and NT v2 for comparison. HyenaDNA represents a Hyena-based model designed for long-context sequence modeling. Caduceus is a bidirectional DNA foundation model developed from the Mamba state space model, with an emphasis on modeling long-range dependencies and representing the reverse-complement property of DNA. Evo2-7b is a large autoregressive generative genomic foundation model based on the StripedHyena 2 architecture, supporting ultralong-context modeling at single-nucleotide resolution and pretrained on large-scale genomic data spanning major branches across the tree of life. To ensure a fair comparison, all baseline models were evaluated under a unified downstream benchmarking framework.

### Additional downstream tasks

#### Splice-site test sets for cross-species evaluation

To further evaluate the cross-species generalization ability of FishNALM and Nucleotide Transformer in a broader fish context, we constructed an independent splice-site test set based on 15 fish species (Supplementary Table 7), including three task types: acceptor, donor, and both. Because some pretraining species lacked high-quality annotation files suitable for standardized splice-site extraction, the independent cross-species evaluation was conducted only on 15 fish species with available genome assemblies and corresponding annotation files. The genome assemblies and corresponding annotation files were all downloaded from NCBI and included *Carassius auratus* (GCF_003368295.1), *Carassius gibelio* (GCF_023724105.1), *Cyprinus carpio* (GCF_018340385.1), *Ctenopharyngodon idella* (GCF_019924925.1), *Micropterus salmoides* (GCF_014851395.1), *Megalobrama amblycephala* (GCF_018812025.1), *Pelteobagrus fulvidraco* (GCF_022655615.1), *Oreochromis aureus* (GCF_013358895.1), *Siniperca chuatsi* (GCF_020085105.1), *Danio rerio* (GCF_049306965.1), *Salmo salar* (GCF_905237065.1), *Epinephelus lanceolatus* (GCF_005281545.1), *Cololabis saira* (GCF_033807715.1), *Larimichthys crocea* (GCF_000972845.2), and *Thunnus thynnus* (GCF_963924715.1). For each species, we first counted the number of transcripts supporting each intron in the GTF file and used this as an indicator of annotation confidence. Only introns supported by more than 10 transcripts and carrying canonical GT/AG splice signals were retained. Subsequently, for the donor and acceptor site of each intron, 299 bp were extracted upstream and downstream, respectively, to construct 600-bp sequence windows, and the corresponding sequences were retrieved from the reference genome to form the positive donor and acceptor sets. On this basis, we further organized independent 15-species test sets for evaluation on the acceptor, donor, and both tasks, which were used for cross-species comparison between FishNALM and NT models (Supplementary Fig. 3).

#### Genomic sequence embedding analysis and visualization

For functional-region embedding analysis, we first constructed BED files for functional regions based on the zebrafish GTF annotation and genome size file, including CDS, intronic, and intergenic regions (Supplementary Fig. 4), and further incorporated 5′UTR and 3′UTR regions in an extended analysis (Supplementary Fig. 5). Regions from different categories were processed, as far as possible, into mutually nonoverlapping high-confidence intervals. Fixed-length windows were then extracted from different functional regions, with the windowing strategy for each category determined according to its regional characteristics using either a “contain” or an “anchor” mode, and the corresponding sequences were retrieved from the reference genome. The extracted sequences were further subjected to unified quality control to remove samples with a high proportion of N bases, high repeat content, low information entropy, or overly biased base composition. Afterward, balanced sampling was performed across categories to generate merged FASTA and label files, which were then used as input to the pretrained FishNALM model for embedding extraction. Finally, PCA (Hotelling 1933) was used for initial dimensionality reduction, followed by t-SNE (Maaten and Hinton 2008) or UMAP (2024) for two-dimensional visualization. Logistic regression or linear SVM was further used for linear evaluation to assess the separability of different functional regions in embedding space.

For cross-species embedding analysis, candidate sequences were selected from genomic window files of 20 fish species under a unified quality-control standard, and equal numbers of sequences were sampled from each species and merged into a cross-species FASTA file and metadata table. These sequences were then input into the pretrained FishNALM model to extract embeddings, which were saved as a feature matrix together with the corresponding metadata. To ensure fairness in visualization, balanced subsampling was further applied to the full set of embeddings so that each species contributed the same number of samples in the two-dimensional projection. Finally, PCA was first used for initial dimensionality reduction, and the embeddings were then projected into two-dimensional space using t-SNE. The resulting embeddings were colored according to species identity and taxonomic group to visualize the clustering patterns of genomic sequences from different fish species in embedding space.

#### Attention enrichment analysis

To assess whether FishNALM develops element-specific internal response patterns to different functional elements in natural genomic contexts, we performed attention enrichment analysis (Supplementary Fig. 6). The basic rationale is that, in the self-attention mechanism, each query token distributes its attention across other tokens; if the model has indeed learned an internal representational preference for a given class of functional elements, then the proportion of attention received by tokens corresponding to that element should exceed the random expectation determined solely by its sequence length. On this basis, we selected six element classes—donor, acceptor, promoter, CTCF binding site, exon body, and intron body—and constructed natural 3-kb genomic windows containing each target element. Among them, donor, acceptor, promoter, and CTCF element intervals were defined directly around their local core regions, whereas exon body and intron body windows were first stably sampled using seed regions, after which the feature masks were redefined according to the true exon body or intron body regions within the full window (Supplementary Table 8). The resulting window sequences were then input into the pretrained FishNALM model to extract token-level attention for each layer and each attention head. The base-pair coordinates of each functional element were mapped to token coordinates, and the attention proportion from all valid queries to the feature tokens was calculated. At the same time, the natural length proportion of the element within the window was used as the background frequency, and the observed attention proportion was compared against this background to evaluate whether different elements received attention enrichment beyond random expectation (Supplementary Table 9). On this basis, we further identified attention heads with element-specific preferences and characterized their layer-wise distribution patterns.

#### Attribution analysis

To dissect the local discriminative basis of FishNALM in prediction tasks, we performed Integrated Gradients (IG) attribution analysis (Sundararajan et al. 2017) using the fine-tuned CTCF classification model. The core idea of IG is to define a series of continuous interpolation points between the real input and a baseline input, compute the gradients of the model output with respect to the input features, and integrate these gradients along the interpolation path to estimate the contribution of each input position to the final prediction. First, zebrafish CTCF ChIP–seq narrowPeak regions were uniformly processed and merged, and fixed-length core positive regions were defined using the summit as the center. These regions were then extended on both sides to generate input sequences of a uniform length of 1 kb. Using these positive samples as references, matched negative samples were constructed with the same sample size and with GC content, N content, and repeat proportion made as similar as possible, thereby forming the dataset used for model training and attribution analysis. For the attribution analysis, we further selected 1,500 sequences that were not used in training as test samples and encoded them into model inputs with the corresponding tokenizer. Attribution scores of the classification output with respect to the input tokens were then computed separately for each sequence and further mapped to base-pair resolution, yielding attribution signals distributed along sequence positions. Based on these signals, we summarized and plotted average attribution curves and sample-level heat maps to evaluate whether the key discriminative information learned by the model was primarily concentrated around the center of CTCF peaks.

#### Synthetic mutation dataset

We constructed multiple classes of 3-kb reference sequence windows (REF windows) and generated the corresponding synthetic single-nucleotide substitution events at predefined target sites. The reference windows covered different functional regions, including intergenic, intronic, promoter, CTCF, splice donor, splice acceptor, internal CDS, start codon, and stop codon regions, with 5,000 reference windows constructed for each category. Intergenic windows were obtained by excluding genic intervals from the whole genome, with the requirement that the entire 3-kb window fall completely within intergenic regions. Intronic windows were constructed after inferring introns from GTF annotations, with windows centered on introns and with additional filtering applied to the central region. Promoter windows were generated from promoter BED files, using the center of the 50-bp core region downstream of the promoter as the window center. CTCF windows were constructed from narrowPeak files, preferentially using the peak summit as the center and reverting to the peak midpoint when the summit was unavailable. For splice sites, both donor and acceptor windows were constructed as 3-kb sequences anchored at the center of the authentic 2-bp splice motif. For coding-sequence-related categories, transcript CDS regions were reconstructed from GTF annotations, and only transcripts with valid structures, an ATG start codon, and a canonical stop codon were retained; for each gene, only the representative transcript corresponding to the longest CDS was kept. Among these, internal CDS windows included only internal canonical codons, excluding start and stop codons, whereas start-codon and stop-codon windows were constructed around the corresponding codons, respectively.

On this basis, each reference window was expanded into paired REF/ALT synthetic mutation events. For intergenic, intronic, promoter, and CTCF windows, the reference base at the central target site was replaced by each of the other three possible bases to generate single-site mutations. For splice donor and splice acceptor windows, the two bases within the 2-bp splice motif were each exhaustively substituted with the other three possible bases. For internal CDS, start codon, and stop codon windows, single-nucleotide substitutions were introduced separately at each of the three positions of the target codon. Coding-region mutations were further classified according to the functional consequences inferred from codon translation before and after mutation. Specifically, internal CDS mutations were categorized as synonymous, missense, or stop_gained, whereas stop-codon mutations were further divided into stop_codon_retained and stop_codon_lost. This yielded a synthetic mutation dataset spanning different functional contexts and potential mutational consequences for subsequent zero-shot mutation effect evaluation.

#### Low- and high-score partition enrichment analysis of real zebrafish SNPs

To construct a real mutation dataset, we used real zebrafish SNPs from Ensembl (Dyer et al. 2025) as input and organized them together with their consequence annotations. First, high-quality SNPs were selected from the raw variant data by retaining only biallelic, single-nucleotide variants for which both REF and ALT were A/C/G/T, and chromosome names were standardized to the RefSeq naming system. The retained variants were then grouped, according to VEP consequence annotations and a predefined priority order, into six categories: stop_gained, splice, missense, synonymous, intronic, and intergenic, while all remaining types were assigned to other. Because the numbers of variants differed substantially across functional categories in the real dataset, balanced sampling was performed from these six SNP categories, retaining a fixed number of variants per category (800 per category) to reduce the impact of class imbalance on subsequent comparisons. Next, reference-allele consistency was checked for each retained site by extracting the corresponding base from the GRCz11 reference genome and comparing it with the REF allele in the sample table, and only SNPs consistent with the reference genome were retained. Finally, 3-kb windows centered on the validated sites were extracted from the reference genome, and the corresponding reference (REF) and alternative (ALT) sequences were constructed, thereby generating a real mutation dataset for subsequent zero-shot scoring and low-/high-score partition enrichment analysis.

#### MAF-based validation using zebrafish population SNPs

To test whether the zero-shot scores produced by FishNALM can preferentially identify rare variants that are more likely to be under purifying selection in a real population genetic context, we performed minor allele frequency (MAF)-based validation using SNPs from publicly available zebrafish population resequencing data (Suurväli et al. 2020). The basic rationale is that variants with stronger potential perturbing effects on sequence function are more likely to be subject to purifying selection and therefore maintained at lower frequencies in populations (Kiezun et al. 2013; Eyre-Walker and Keightley 2007). Thus, if the model scores are biologically meaningful, the set of low-scoring variants should correspond to a lower mean MAF. Specifically, we first extracted biallelic SNPs from the raw VCF files and retained information including CHROM, POS, REF, ALT, AF, and NS. The MAF for each site was calculated as maf = min(AF, 1 − AF) (Zhang et al. 2015). Basic quality control was then applied, retaining only single-nucleotide sites with REF and ALT both in A/C/G/T, valid MAF values, and no duplicated records. Chromosome names were standardized to match the reference genome naming system according to the assembly report, and an additional NS threshold filter was applied. To preserve the overall distributional characteristics of MAF in the real population while constructing the analysis set, we performed proportional stratified sampling across MAF bins and allocated sample counts to each bin using the largest remainder method, ultimately obtaining 120,000 SNPs. Reference-allele consistency was then checked for all retained sites, and 3-kb paired REF/ALT sequences were constructed centered on the validated sites. The same set of events was subsequently scored in a zero-shot manner using FishNALM and the comparison models, ranked from low to high by cosine similarity, and merged with VEP annotations to distinguish coding from noncoding sites. Finally, within coding and noncoding regions separately, we calculated the mean MAF of the lowest-scoring 50%, 10%, 5%, and 1% of variants to evaluate whether different models could preferentially enrich rarer population variants in the low-score partition.

## ACKNOWLEDGMENTS

We thank all the researchers for their generosity in making their data publicly available.

We gratefully acknowledge the School of Linguistic Sciences And Arts, Jiangsu Normal University, for providing computational support for this study, particularly access to an NVIDIA H100 80GB HBM3 server used for Evo2 model testing.

## AUTHOR CONTRIBUTIONS

Bo Wang: Conceptualization, Methodology, Software, Formal analysis, Data curation, Writing—original draft.

Zhiyong Cao: Methodology, Formal analysis, Visualization, Validation, Writing—review & editing.

Qi Fang: Data curation, Writing—original draft.

Shuo Wang: Data curation, Formal analysis.

Yiliang Wei: Resources.

Wanting Zhang: Data curation.

Yingyin Cheng: Supervision.

Yonghua Sun: Resources, Supervision.

Mijuan Shi: Conceptualization, Supervision, Funding acquisition, Writing—review & editing.

Xiao-Qin Xia: Conceptualization, Supervision, Project administration, Funding acquisition, Writing—review & editing.

## DATA ACCESS

The pretrained FishNALM models and related resources are publicly available on Hugging Face (https://huggingface.co/bioinfoihb). The online prediction platform can be accessed at http://bioinfo.ihb.ac.cn/fishnalm. A project overview, usage instructions, and links to related resources are provided on the GitHub page (https://github.com/bioinfoihb/FishNALM-overview). The full source code of FishNALM is not yet publicly available and will be released on GitHub (https://github.com/bioinfoihb/FishNALM) upon publication of the paper.

## REFERENCES

Bommasani R, Hudson DA, Adeli E, Altman R, Arora S, von Arx S, Bernstein MS, Bohg J, Bosselut A, Brunskill E, et al. 2021. On the Opportunities and Risks of Foundation Models. https://ui.adsabs.harvard.edu/abs/2021arXiv210807258B (Accessed March 17, 2026).

Braasch I, Gehrke AR, Smith JJ, Kawasaki K, Manousaki T, Pasquier J, Amores A, Desvignes T, Batzel P, Catchen J, et al. 2016. The spotted gar genome illuminates vertebrate evolution and facilitates human-teleost comparisons. Nat Genet 48: 427–437.

Brandes N, Ofer D, Peleg Y, Rappoport N, Linial M. 2022. ProteinBERT: a universal deep-learning model of protein sequence and function. Bioinformatics 38: 2102–2110.

Brixi G, Durrant MG, Ku J, Naghipourfar M, Poli M, Sun G, Brockman G, Chang D, Fanton A, Gonzalez GA, et al. 2026. Genome modelling and design across all domains of life with Evo 2. Nature 1–13.

Calo E, Wysocka J. 2013. Modification of enhancer chromatin: what, how, and why? Mol Cell 49: 825–837.

Dalla-Torre H, Gonzalez L, Mendoza-Revilla J, Lopez Carranza N, Grzywaczewski AH, Oteri F, Dallago C, Trop E, de Almeida BP, Sirelkhatim H, et al. 2025. Nucleotide Transformer: building and evaluating robust foundation models for human genomics. Nat Methods 22: 287–297.

Dao T. 2023. FlashAttention-2: Faster Attention with Better Parallelism and Work Partitioning. https://openreview.net/forum?id=mZn2Xyh9Ec&utm_source=chatgpt.com (Accessed March 28, 2026).

Devlin J, Chang M-W, Lee K, Toutanova K. 2019. BERT: Pre-training of Deep Bidirectional Transformers for Language Understanding. In Proceedings of the 2019 Conference of the North American Chapter of the Association for Computational Linguistics: Human Language Technologies, Volume 1 (Long and Short Papers) (eds. J. Burstein, C. Doran, and T. Solorio), pp. 4171–4186, Association for Computational Linguistics, Minneapolis, Minnesota https://aclanthology.org/N19-1423/ (Accessed March 17, 2026).

Dreos R, Ambrosini G, Périer RC, Bucher P. 2015. The Eukaryotic Promoter Database: expansion of EPDnew and new promoter analysis tools. Nucleic Acids Res 43: D92–96.

Dyer SC, Austine-Orimoloye O, Azov AG, Barba M, Barnes I, Barrera-Enriquez VP, Becker A, Bennett R, Beracochea M, Berry A, et al. 2025. Ensembl 2025. Nucleic Acids Res 53: D948–D957.

Elnaggar A, Heinzinger M, Dallago C, Rehawi G, Wang Y, Jones L, Gibbs T, Feher T, Angerer C, Steinegger M, et al. 2022. ProtTrans: Toward Understanding the Language of Life Through Self-Supervised Learning. IEEE Transactions on Pattern Analysis and Machine Intelligence 44: 7112–7127.

Eyre-Walker A, Keightley PD. 2007. The distribution of fitness effects of new mutations. Nat Rev Genet 8: 610–618.

Fan G, Song Y, Yang L, Huang X, Zhang S, Zhang M, Yang X, Chang Y, Zhang H, Li Y, et al. 2020. Initial data release and announcement of the 10,000 Fish Genomes Project (Fish10K). Gigascience 9: giaa080.

Fishman V, Kuratov Y, Shmelev A, Petrov M, Penzar D, Shepelin D, Chekanov N, Kardymon O, Burtsev M. 2025. GENA-LM: a family of open-source foundational DNA language models for long sequences. Nucleic Acids Res 53: gkae1310.

Franke M, De la Calle-Mustienes E, Neto A, Almuedo-Castillo M, Irastorza-Azcarate I, Acemel RD, Tena JJ, Santos-Pereira JM, Gómez-Skarmeta JL. 2021. CTCF knockout in zebrafish induces alterations in regulatory landscapes and developmental gene expression. Nat Commun 12: 5415.

Hickey GJ, Wike CL, Nie X, Guo Y, Tan M, Murphy PJ, Cairns BR. 2022. Establishment of developmental gene silencing by ordered polycomb complex recruitment in early zebrafish embryos. Elife 11: e67738.

Hotelling H. 1933. Analysis of a complex of statistical variables into principal components. Journal of Educational Psychology 24: 498–520.

Houston RD, Bean TP, Macqueen DJ, Gundappa MK, Jin YH, Jenkins TL, Selly SLC, Martin SAM, Stevens JR, Santos EM, et al. 2020. Harnessing genomics to fast-track genetic improvement in aquaculture. Nat Rev Genet 21: 389–409.

Jaganathan K, Panagiotopoulou SK, McRae JF, Darbandi SF, Knowles D, Li YI, Kosmicki JA, Arbelaez J, Cui W, Schwartz GB, et al. 2019. Predicting Splicing from Primary Sequence with Deep Learning. Cell 176: 535–548.e24.

Jaillon O, Aury J-M, Brunet F, Petit J-L, Stange-Thomann N, Mauceli E, Bouneau L, Fischer C, Ozouf-Costaz C, Bernot A, et al. 2004. Genome duplication in the teleost fish Tetraodon nigroviridis reveals the early vertebrate proto-karyotype. Nature 431: 946–957.

Ji Y, Zhou Z, Liu H, Davuluri RV. 2021. DNABERT: pre-trained Bidirectional Encoder Representations from Transformers model for DNA-language in genome. Bioinformatics 37: 2112–2120.

Johnston IA, Kent MP, Boudinot P, Looseley M, Bargelloni L, Faggion S, Merino GA, Ilsley GR, Bobe J, Tsigenopoulos CS, et al. 2024. Advancing fish breeding in aquaculture through genome functional annotation. Aquaculture 583: 740589.

Jumper J, Evans R, Pritzel A, Green T, Figurnov M, Ronneberger O, Tunyasuvunakool K, Bates R, Žídek A, Potapenko A, et al. 2021. Highly accurate protein structure prediction with AlphaFold. Nature 596: 583–589.

Karollus A, Hingerl J, Gankin D, Grosshauser M, Klemon K, Gagneur J. 2024. Species-aware DNA language models capture regulatory elements and their evolution. Genome Biol 25: 83.

Kiezun A, Pulit SL, Francioli LC, Dijk F van, Swertz M, Boomsma DI, Duijn CM van, Slagboom PE, Ommen GJB van, Wijmenga C, et al. 2013. Deleterious Alleles in the Human Genome Are on Average Younger Than Neutral Alleles of the Same Frequency. PLOS Genetics 9: e1003301.

Kucinski J, Tallan A, Taslim C, Vontell AM, Silvius KM, Wang M, Cannon MV, Stanton BZ, Kendall GC. 2025. Rhabdomyosarcoma fusion oncoprotein initially pioneers a neural signature in vivo. Cell Reports 44. https://www.cell.com/cell-reports/abstract/S2211-1247(25)00694-1 (Accessed April 14, 2026).

Lee MT, Bonneau AR, Takacs CM, Bazzini AA, DiVito KR, Fleming ES, Giraldez AJ. 2013. Nanog, Pou5f1 and SoxB1 activate zygotic gene expression during the maternal-to-zygotic transition. Nature 503: 360–364.

Leichsenring M, Maes J, Mössner R, Driever W, Onichtchouk D. 2013. Pou5f1 Transcription Factor Controls Zygotic Gene Activation In Vertebrates. Science 341: 1005–1009.

Lin MF, Jungreis I, Kellis M. 2011. PhyloCSF: a comparative genomics method to distinguish protein coding and non-coding regions. Bioinformatics 27: i275–i282.

Linderman GC, Rachh M, Hoskins JG, Steinerberger S, Kluger Y. 2019. Efficient Algorithms for t-distributed Stochastic Neighborhood Embedding. Nat Methods 16: 243–245.

Maaten L van der, Hinton G. 2008. Visualizing Data using t-SNE. Journal of Machine Learning Research 9: 2579–2605.

Marquet C, Heinzinger M, Olenyi T, Dallago C, Erckert K, Bernhofer M, Nechaev D, Rost B. 2022. Embeddings from protein language models predict conservation and variant effects. Hum Genet 141: 1629–1647.

Mendoza-Revilla J, Trop E, Gonzalez L, Roller M, Dalla-Torre H, de Almeida BP, Richard G, Caton J, Lopez Carranza N, Skwark M, et al. 2024. A foundational large language model for edible plant genomes. Commun Biol 7: 835.

Nagasaki M, Yasuda J, Katsuoka F, Nariai N, Kojima K, Kawai Y, Yamaguchi-Kabata Y, Yokozawa J, Danjoh I, Saito S, et al. 2015. Rare variant discovery by deep whole-genome sequencing of 1,070 Japanese individuals. Nat Commun 6: 8018.

Near TJ, Eytan RI, Dornburg A, Kuhn KL, Moore JA, Davis MP, Wainwright PC, Friedman M, Smith WL. 2012. Resolution of ray-finned fish phylogeny and timing of diversification. Proceedings of the National Academy of Sciences 109: 13698–13703.

Nguyen E, Poli M, Durrant MG, Kang B, Katrekar D, Li DB, Bartie LJ, Thomas AW, King SH, Brixi G, et al. 2024. Sequence modeling and design from molecular to genome scale with Evo. Science 386: eado9336.

Nguyen E, Poli M, Faizi M, Thomas AW, Sykes CB, Wornow M, Patel A, Rabideau C, Massaroli S, Bengio Y, et al. 2023. HyenaDNA: long-range genomic sequence modeling at single nucleotide resolution. In Proceedings of the 37th International Conference on Neural Information Processing Systems, NIPS ’23, pp. 43177–43201, Curran Associates Inc., Red Hook, NY, USA.

Nora EP, Goloborodko A, Valton A-L, Gibcus JH, Uebersohn A, Abdennur N, Dekker J, Mirny LA, Bruneau BG. 2017. Targeted Degradation of CTCF Decouples Local Insulation of Chromosome Domains from Genomic Compartmentalization. Cell 169: 930–944.e22.

OpenAI, Achiam J, Adler S, Agarwal S, Ahmad L, Akkaya I, Aleman FL, Almeida D, Altenschmidt J, Altman S, et al. 2024. GPT-4 Technical Report. http://arxiv.org/abs/2303.08774 (Accessed March 17, 2026).

Policarpi C, Munafò M, Tsagkris S, Carlini V, Hackett JA. 2024. Systematic epigenome editing captures the context-dependent instructive function of chromatin modifications. Nat Genet 56: 1168–1180.

Press O, Smith N, Lewis M. 2021. Train Short, Test Long: Attention with Linear Biases Enables Input Length Extrapolation. https://openreview.net/forum?id=R8sQPpGCv0 (Accessed March 28, 2026).

Quintana-Murci L. 2016. Understanding rare and common diseases in the context of human evolution. Genome Biol 17: 225.

Ravi V, Venkatesh B. 2018. The Divergent Genomes of Teleosts. Annual Review of Animal Biosciences 6: 47–68.

Reinar WB, Tørresen OK, Nederbragt AJ, Matschiner M, Jentoft S, Jakobsen KS. 2023. Teleost genomic repeat landscapes in light of diversification rates and ecology. Mob DNA 14: 14.

Rhie A, McCarthy SA, Fedrigo O, Damas J, Formenti G, Koren S, Uliano-Silva M, Chow W, Fungtammasan A, Kim J, et al. 2021. Towards complete and error-free genome assemblies of all vertebrate species. Nature 592: 737–746.

Rives A, Meier J, Sercu T, Goyal S, Lin Z, Liu J, Guo D, Ott M, Zitnick CL, Ma J, et al. 2021. Biological structure and function emerge from scaling unsupervised learning to 250 million protein sequences. Proceedings of the National Academy of Sciences 118: e2016239118.

Sahu B, Hartonen T, Pihlajamaa P, Wei B, Dave K, Zhu F, Kaasinen E, Lidschreiber K, Lidschreiber M, Daub CO, et al. 2022. Sequence determinants of human gene regulatory elements. Nat Genet 54: 283–294.

Schiff Y, Kao C-H, Gokaslan A, Dao T, Gu A, Kuleshov V. 2024. Caduceus: Bi-Directional Equivariant Long-Range DNA Sequence Modeling. http://arxiv.org/abs/2403.03234 (Accessed March 31, 2026).

Schwartz SH, Silva J, Burstein D, Pupko T, Eyras E, Ast G. 2008. Large-scale comparative analysis of splicing signals and their corresponding splicing factors in eukaryotes. Genome Res 18: 88–103.

Sennrich R, Haddow B, Birch A. 2016. Neural Machine Translation of Rare Words with Subword Units. In Proceedings of the 54th Annual Meeting of the Association for Computational Linguistics (Volume 1: Long Papers) (eds. K. Erk and N.A. Smith), pp. 1715–1725, Association for Computational Linguistics, Berlin, Germany https://aclanthology.org/P16-1162/ (Accessed March 28, 2026).

Shen X, Li JX, Yang M, Shi L, Chen K, Li X. 2026. A foundation model for nucleotide sequences. Nucleic Acids Res 54: gkag083.

Sheth N, Roca X, Hastings ML, Roeder T, Krainer AR, Sachidanandam R. 2006. Comprehensive splice-site analysis using comparative genomics. Nucleic Acids Res 34: 3955–3967.

Slattery M, Zhou T, Yang L, Dantas Machado AC, Gordân R, Rohs R. 2014. Absence of a simple code: how transcription factors read the genome. Trends Biochem Sci 39: 381–399.

Spaink HP, Jansen HJ, Dirks RP. 2014. Advances in genomics of bony fish. Brief Funct Genomics 13: 144–156.

Sundararajan M, Taly A, Yan Q. 2017. Axiomatic Attribution for Deep Networks. In Proceedings of the 34th International Conference on Machine Learning, pp. 3319–3328, PMLR https://proceedings.mlr.press/v70/sundararajan17a.html (Accessed April 6, 2026).

Suurväli J, Whiteley AR, Zheng Y, Gharbi K, Leptin M, Wiehe T. 2020. The Laboratory Domestication of Zebrafish: From Diverse Populations to Inbred Substrains. Mol Biol Evol 37: 1056–1069.

Tang Z, Somia N, Yu Y, Koo PK. 2024. Evaluating the representational power of pre-trained DNA language models for regulatory genomics. bioRxiv 2024.02.29.582810.

Vaswani A, Shazeer N, Parmar N, Uszkoreit J, Jones L, Gomez AN, Kaiser L, Polosukhin I. 2023. Attention Is All You Need. http://arxiv.org/abs/1706.03762 (Accessed March 28, 2026).

Vig J, Madani A, Varshney LR, Xiong C, Socher R, Rajani NF. 2020. BERTology Meets Biology: Interpreting Attention in Protein Language Models. 2020.06.26.174417. https://www.biorxiv.org/content/10.1101/2020.06.26.174417v2 (Accessed April 6, 2026).

Volff J-N. 2005. Genome evolution and biodiversity in teleost fish. Heredity 94: 280–294.

Wang H, Zhang Y, Chen J, Zhan J, Zhou Y. 2026. Zero-shot benchmarking of RNA language models in structural, functional, and evolutionary learning. Brief Bioinform 27: bbag098.

Yang H, Luan Y, Liu T, Lee HJ, Fang L, Wang Y, Wang X, Zhang B, Jin Q, Ang KC, et al. 2020a. A map of cis-regulatory elements and 3D genome structures in zebrafish. Nature 588: 337–343.

Yang L, Xu Z, Zeng H, Sun N, Wu B, Wang C, Bo J, Li L, Dong Y, He S. 2020b. FishDB: an integrated functional genomics database for fishes. BMC Genomics 21: 801.

Zeng J, Zhu S, Yan H. 2009. Towards accurate human promoter recognition: a review of currently used sequence features and classification methods. Brief Bioinform 10: 498–508.

Zhai J, Gokaslan A, Hsu S-K, Chen S-P, Liu Z-Y, Marroquin E, Czech E, Cannon B, Berthel A, Romay MC, et al. 2025a. PlantCAD2: A Long-Context DNA Language Model for Cross-Species Functional Annotation in Angiosperms. 2025.08.27.672609. https://www.biorxiv.org/content/10.1101/2025.08.27.672609v3 (Accessed March 17, 2026).

Zhai J, Gokaslan A, Schiff Y, Berthel A, Liu Z-Y, Lai W-Y, Miller ZR, Scheben A, Stitzer MC, Romay MC, et al. 2025b. Cross-species modeling of plant genomes at single-nucleotide resolution using a pretrained DNA language model. Proceedings of the National Academy of Sciences 122: e2421738122.

Zhang Y, Blanton M, Almashaqbeh G. 2015. Secure distributed genome analysis for GWAS and sequence comparison computation. BMC Med Inform Decis Mak 15: S4.

Zhou J, Troyanskaya OG. 2015. Predicting effects of noncoding variants with deep learning–based sequence model. Nat Methods 12: 931–934.

Zhou Q, Wang J, Li J, Chen Z, Wang N, Li M, Wang L, Si Y, Lu S, Cui Z, et al. 2024a. Decoding the fish genome opens a new era in important trait research and molecular breeding in China. Sci China Life Sci 67: 2064–2083.

Zhou Z, Ji Y, Li W, Dutta P, Davuluri R, Liu H. 2024b. DNABERT-2: Efficient Foundation Model and Benchmark For Multi-Species Genomes. International Conference on Learning Representations 2024: 41642–41665.

2024. Uniform manifold approximation and projection. Nat Rev Methods Primers 4: 83.

