## Supplementary Material for "FishNALM: A Family of DNA Language Models for Economically Important Fish Genomics"

### Supplementary Figures

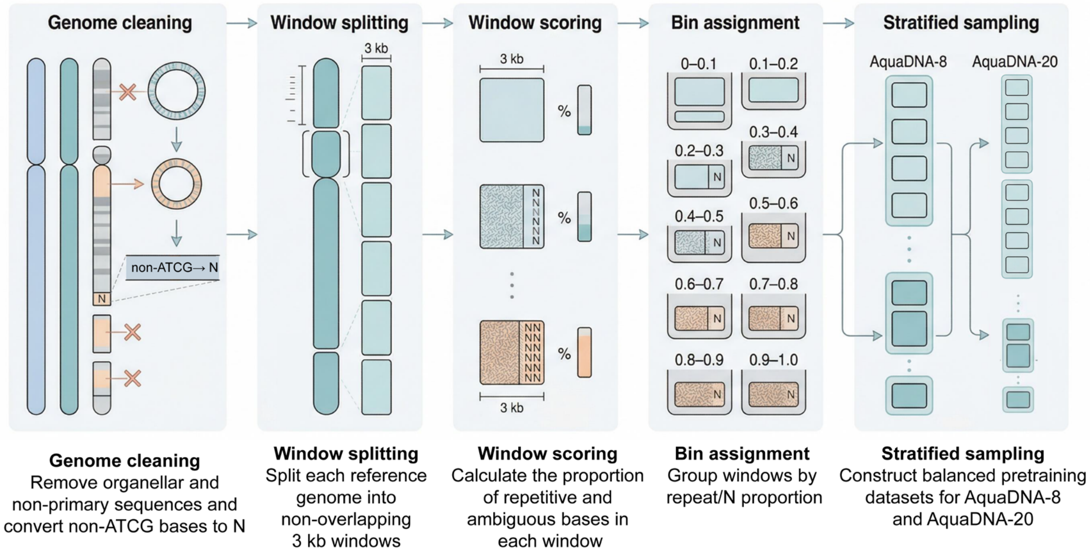


**Supplementary Fig. 1:** Construction of the FishNALM pre-training corpus. Reference genomes were first cleaned by removing organellar and other non-primary sequences, and non-ATCG bases were converted to N. The retained sequences were then split into non-overlapping 3 kb windows. For each window, the proportions of repetitive bases and ambiguous bases (N) were calculated, and windows were assigned to bins according to their repeat/N proportions. Stratified sampling was then performed across bins to construct the balanced pre-training datasets for FishNALM-8 and FishNALM-20.

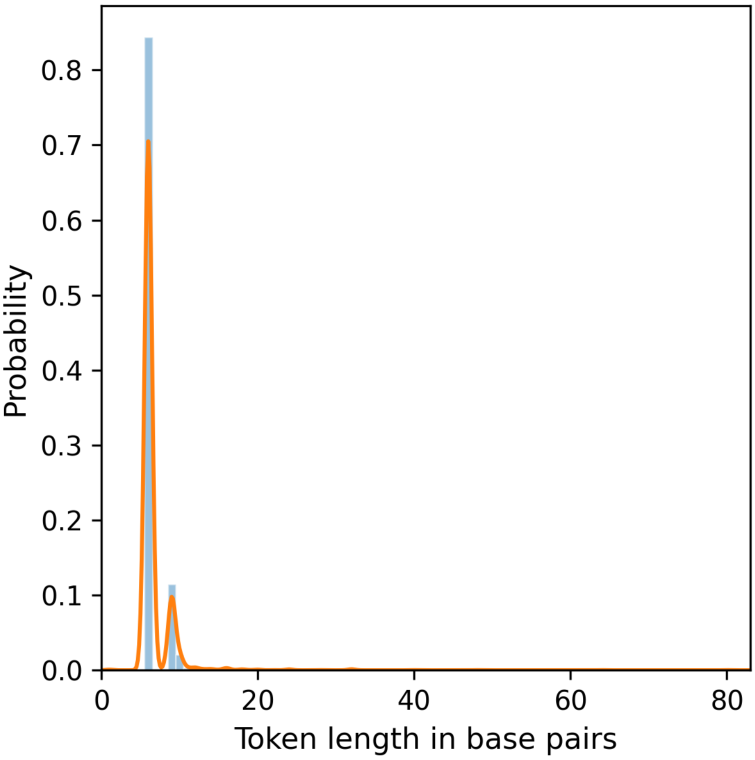


**Supplementary Fig. 2:** Distribution of token lengths in the hybrid vocabulary. Token lengths in the final FishNALM vocabulary are predominantly concentrated at 6 bp, corresponding to the fixed-length 6-mer backbone, while a smaller fraction of longer BPE-derived tokens is also retained. This distribution indicates that the hybrid tokenization strategy preserves the 6-mer-based representation while further incorporating frequent variable-length subsequence patterns.

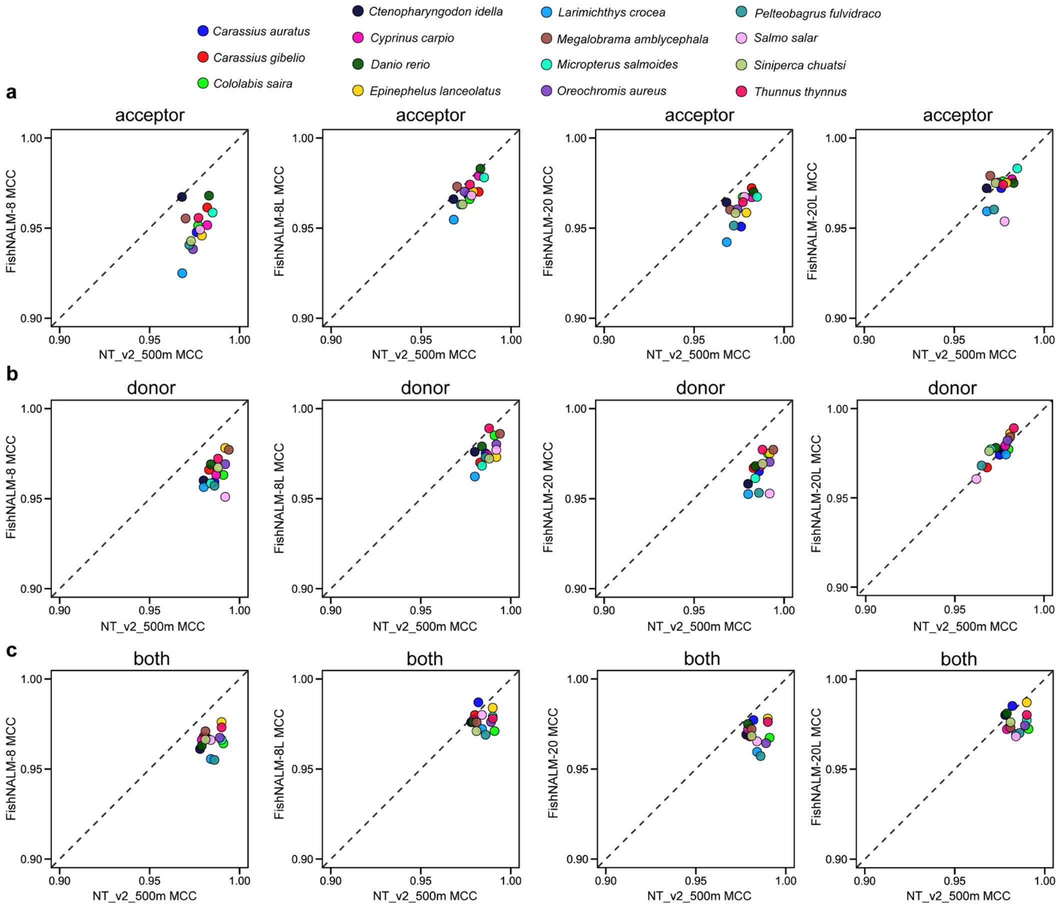


**Supplementary Fig. 3:** Species-level comparison of splice-site prediction performance between FishNALM models and NT_v2-500m across the 15-fish independent test set. a–c, Pairwise MCC comparisons for the acceptor (a), donor (b) and both (c) tasks. In each panel, each point represents one species and colors denote species identity. From left to right, the y axis shows the MCC of FishNALM-8, FishNALM-8L, FishNALM-20 and FishNALM-20L, whereas the x axis shows the MCC of NT_v2-500m. The dashed line indicates equal performance between the two models.

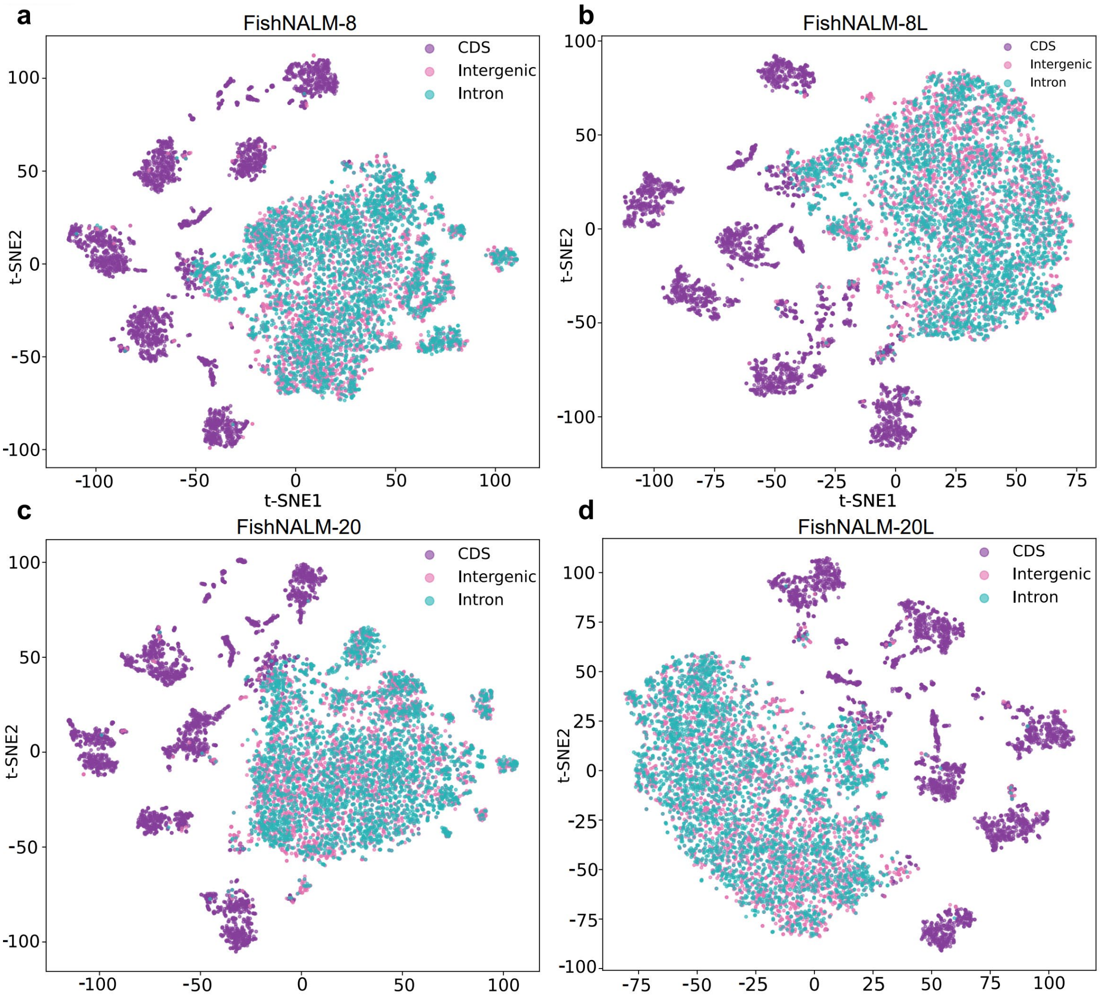


**Supplementary Fig. 4:** t-SNE projections of embeddings of three genomic elements across FishNALM models. a–d, t-SNE projections of sequence embeddings for CDS, intergenic and intron regions generated by FishNALM-8 (a), FishNALM-8L (b), FishNALM-20 (c) and FishNALM-20L (d).

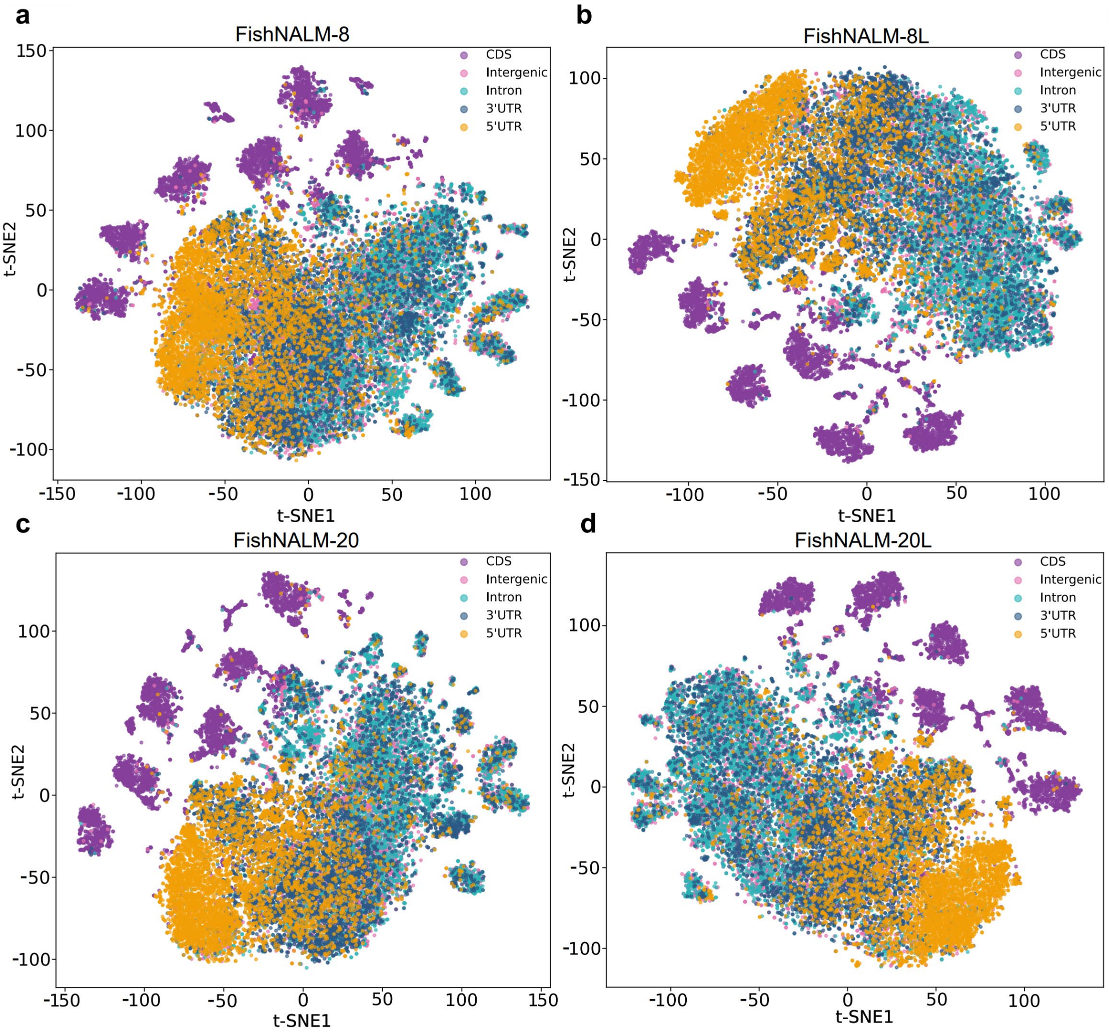


**Supplementary Fig. 5:** t-SNE projections of embeddings of five genomic elements across FishNALM models. a–d, t-SNE projections of sequence embeddings for CDS, intergenic, intron, 3′UTR and 5′UTR regions generated by FishNALM-8 (a), FishNALM-8L (b), FishNALM-20 (c) and FishNALM-20L (d).

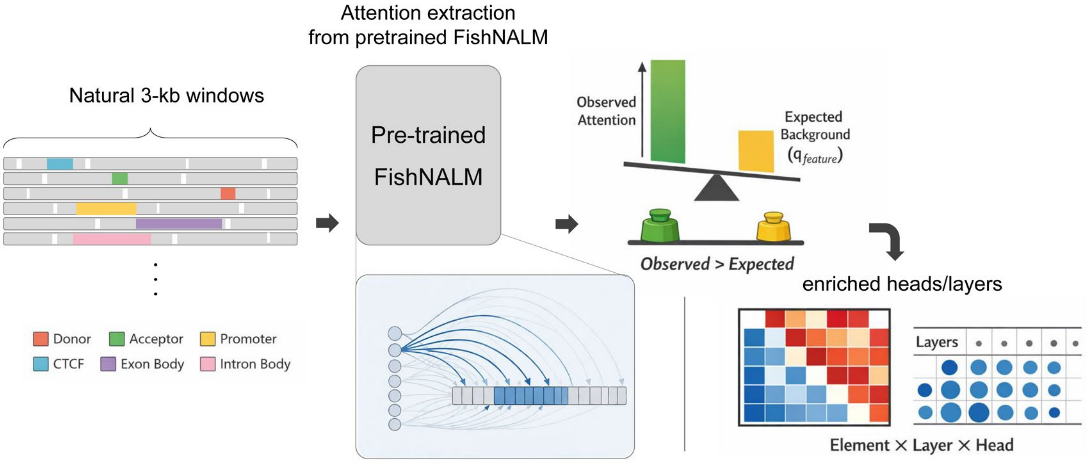



**Supplementary Fig. 6:** Schematic overview of the attention enrichment analysis in FishNALM. Natural 3-kb genomic windows containing donor, acceptor, promoter, CTCF binding site, exon body or intron body were used as input to the pretrained FishNALM model. Token-level attention was extracted and the observed attention proportion assigned to feature tokens was compared with the expected background proportion based on the natural length fraction of the feature in each window ($q_{\text{feature}}$). Heads and layers with observed attention greater than the expected background were identified as enriched, and summarized across elements, layers and heads.

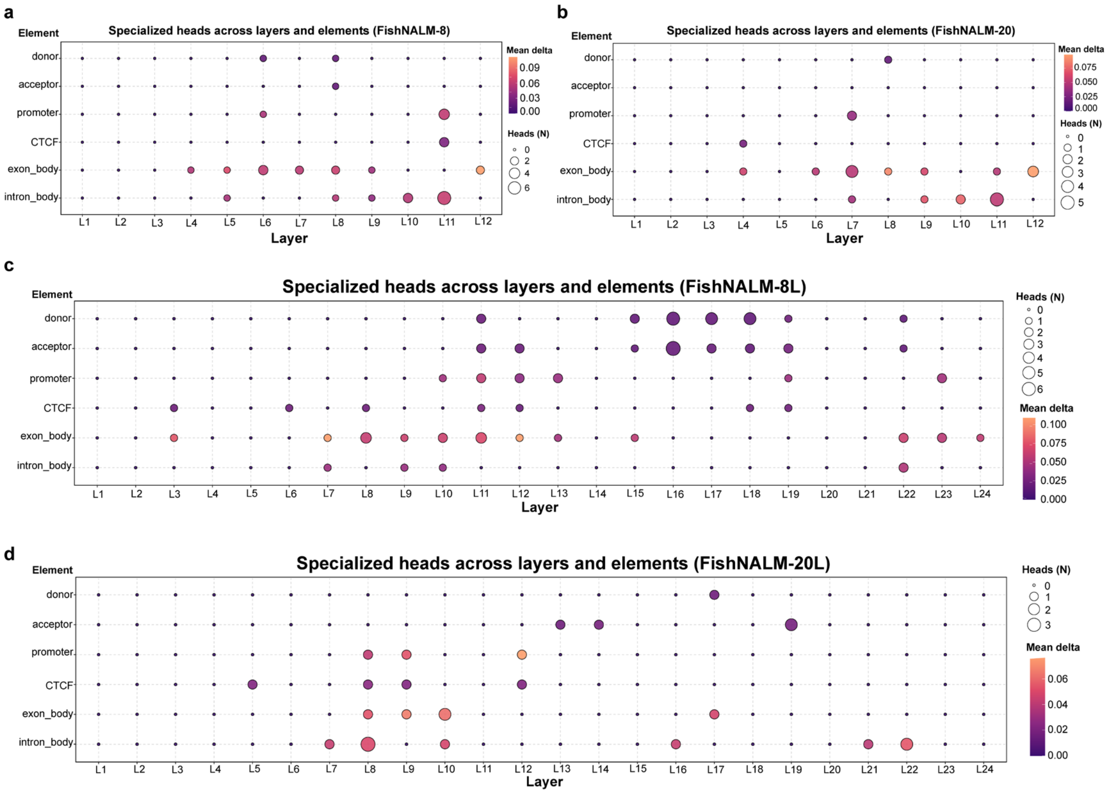


**Supplementary Fig. 7:** Specialized attention heads across layers and genomic elements in FishNALM models. a–d, Bubble plots showing the distribution of specialized attention heads across layers for donor, acceptor, promoter, CTCF, exon body and intron body in FishNALM-8 (a), FishNALM-20 (b), FishNALM-8L (c) and FishNALM-20L (d). Circle size indicates the number of specialized heads, and color indicates the mean delta value.

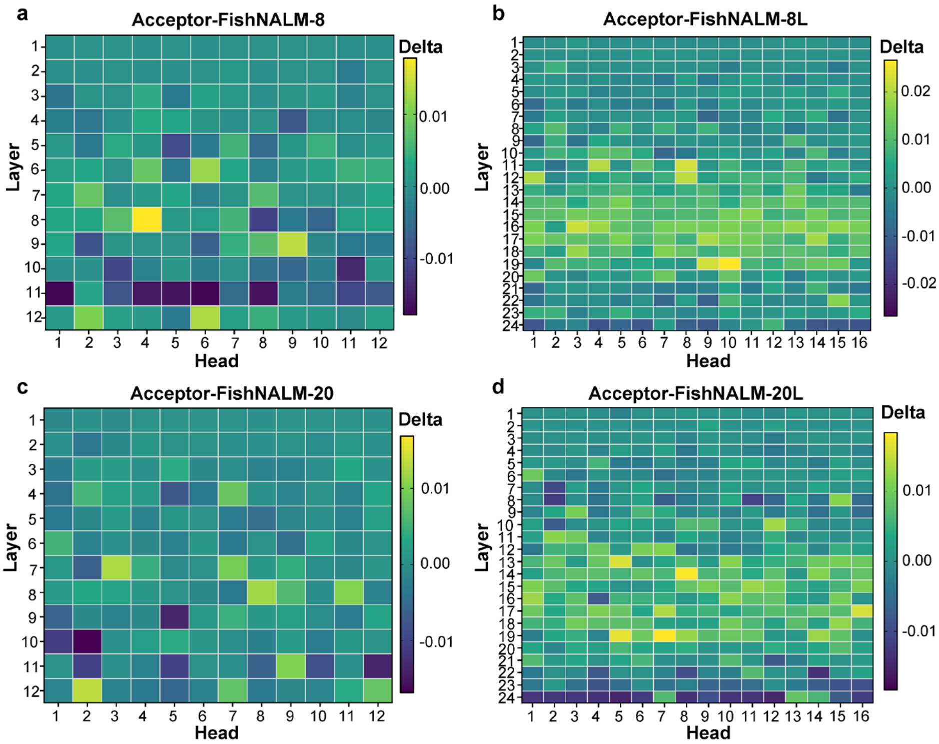



**Supplementary Fig. 8:** FishNALM models’ attention delta per head computed for acceptor sites.

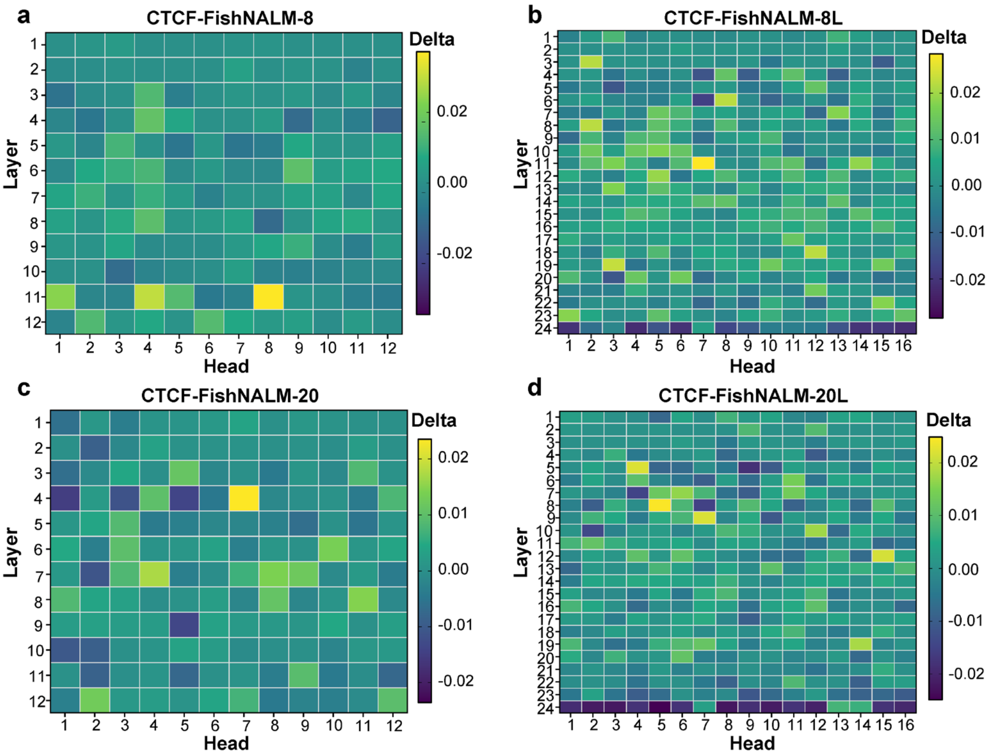

**Supplementary Fig. 9:** FishNALM models’ attention delta per head computed for CTCF binding sites.

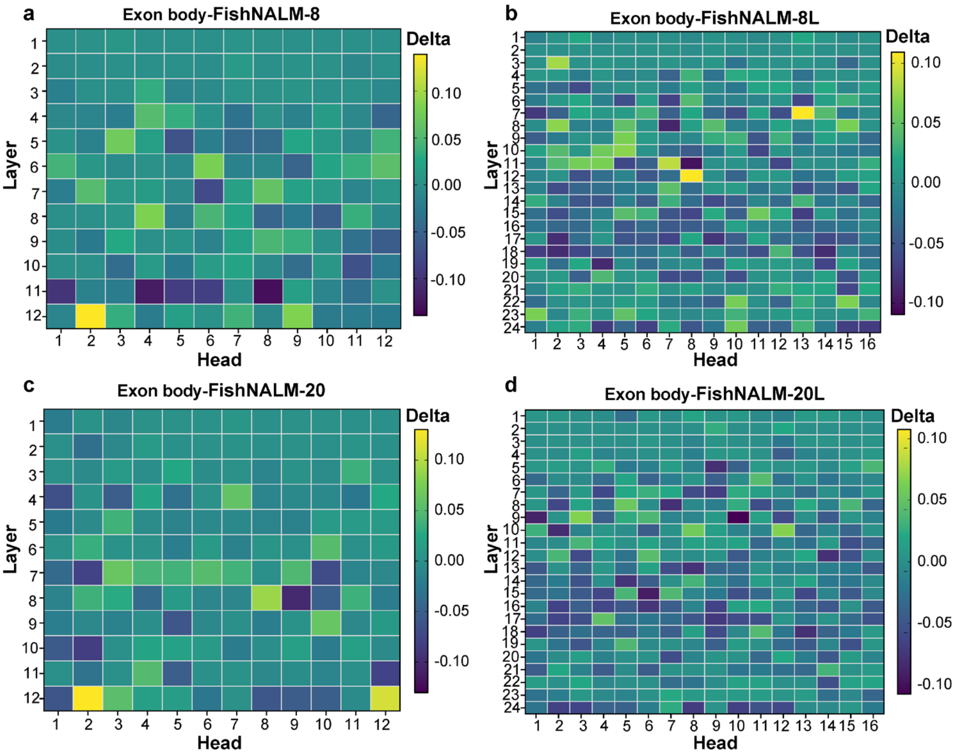



**Supplementary Fig. 10:** FishNALM models’ attention delta per head computed for exon body regions.

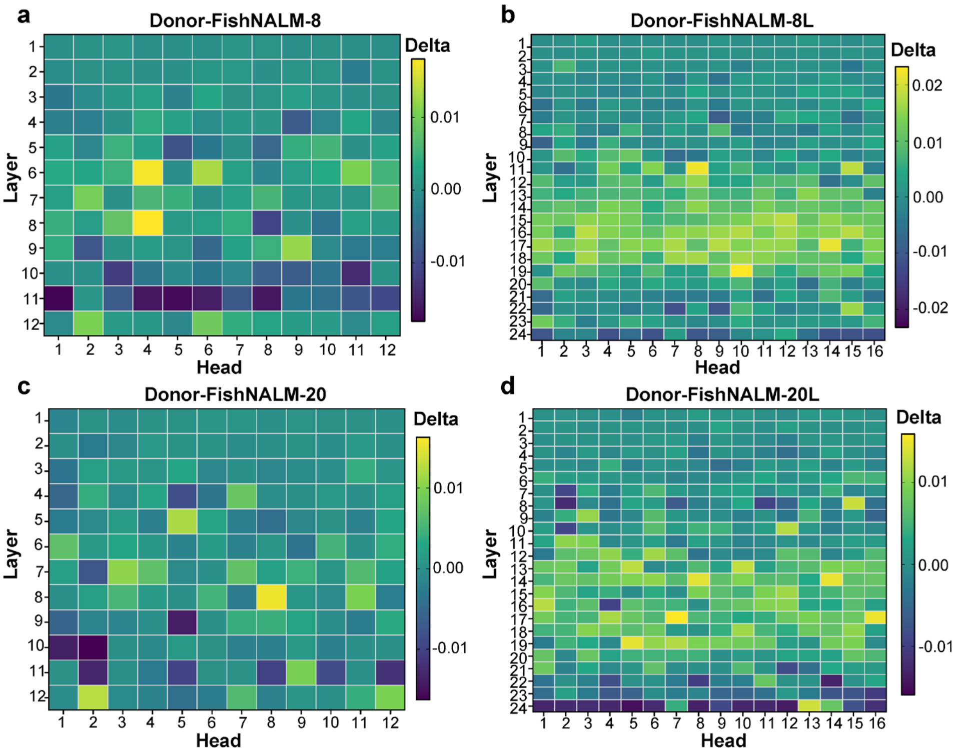



**Supplementary Fig. 11:** FishNALM models’ attention delta per head computed for donor sites.

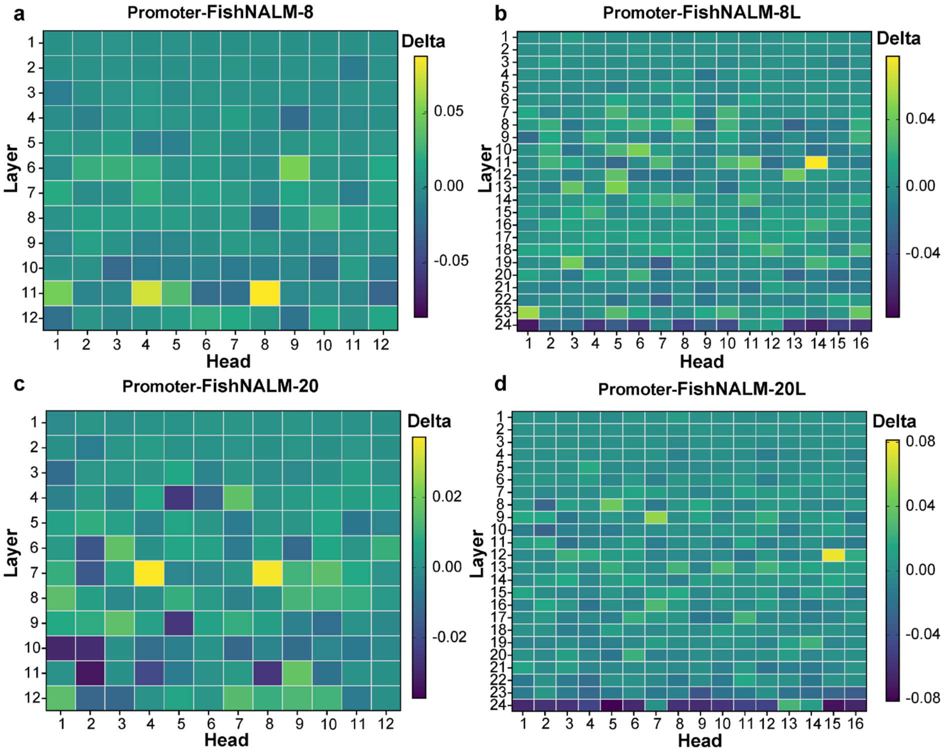



**Supplementary Fig. 12:** FishNALM models’ attention delta per head computed for promoters.

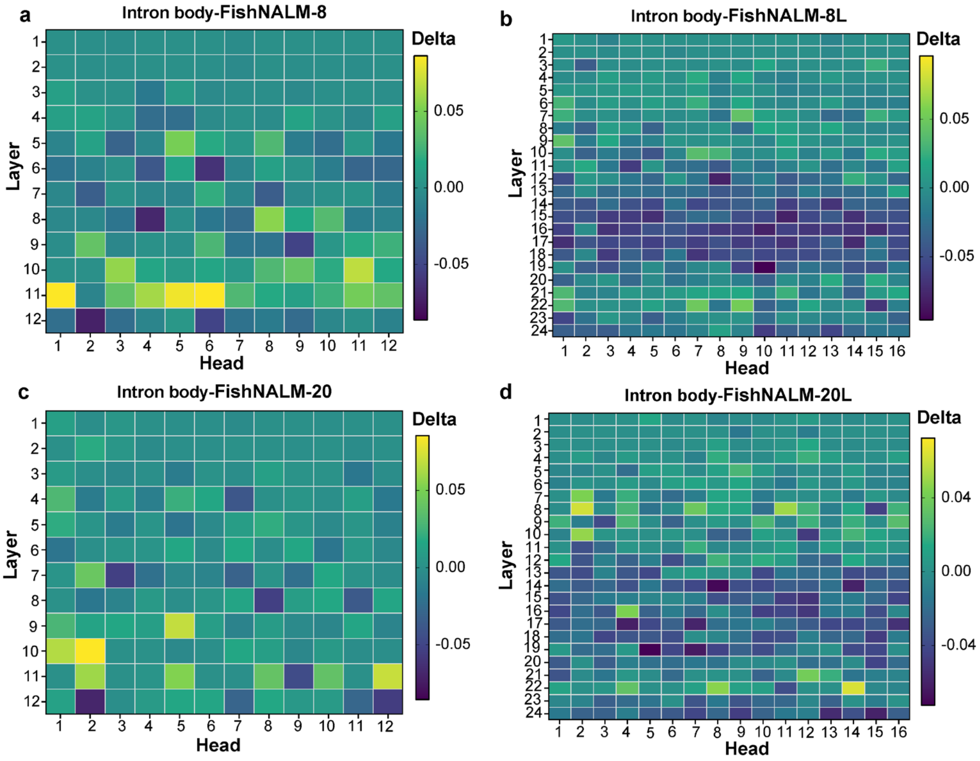



**Supplementary Fig. 13:** FishNALM models’ attention delta per head computed for intron body regions.

### Supplementary Tables

| Model | Training set | Taxonomic scope | Layers | Hidden size | Params | Tokenization | Vocab size | Max length (tokens) | Objective |
| --- | --- | --- | --- | --- | --- | --- | --- | --- | --- |
| FishNALM-8 | 8 genomes | representative cyprinid species | 12 | 768 | 90M | 6-mer + BPE | 4863 | 512 | MLM |
| FishNALM-8L | 8 genomes | representative cyprinid species | 12 | 1024 | 310M | 6-mer + BPE | 4863 | 512 | MLM |
| FishNALM-20 | 20 genomes | diverse teleost fish species | 24 | 768 | 90M | 6-mer + BPE | 4863 | 512 | MLM |
| FishNALM-20L | 20 genomes | diverse teleost fish species | 24 | 1024 | 310M | 6-mer + BPE | 4863 | 512 | MLM |

**Supplementary Table 1: Model configurations of the FishNALM family.**

FishNALM includes four pretrained models spanning two training-set scales (8 genomes and 20 genomes) and two parameter scales (~90M and ~310M). All models were trained with MLM using a shared 6-mer + BPE vocabulary of 4,863 tokens and a maximum input length of 512 tokens.

| Species | Common name | Assembly accession | Dataset group | Processed genome size (Gb) | Total 3 kb windows | Selected for FishNALM-8 (Gb) | Selected for FishNALM-20 (Gb) |
| --- | --- | --- | --- | --- | --- | --- | --- |
| *Danio rerio* | zebrafish | GCF_049306965.1 | Core 8 | 1.449 | 478162 | 0.361 | 0.352 |
| *Carassius gibelio* | Prussian carp | GCF_023724105.1 | Core 8 | 1.583 | 524733 | 0.420 | 0.411 |
| *Cyprinus carpio* | common carp | GCF_018340385.1 | Core 8 | 1.531 | 502728 | 0.403 | 0.394 |
| *Ctenopharyngodon idella* | grass carp | GCF_019924925.1 | Core 8 | 0.892 | 297087 | 0.390 | 0.381 |
| *Mylopharyngodon piceus* | black carp | GCA_039654765.1 | Core 8 | 0.817 | 271613 | 0.381 | 0.372 |
| *Hypophthalmichthys molitrix* | silver carp | GCA_037950675.1 | Core 8 | 0.848 | 282562 | 0.388 | 0.379 |
| *Hypophthalmichthys nobilis* | bighead carp | GCA_037950665.1 | Core 8 | 0.862 | 287346 | 0.389 | 0.380 |
| *Megalobrama amblycephala* | blunt snout bream | GCF_018812025.1 | Core 8 | 1.078 | 357690 | 0.400 | 0.391 |
| *Micropterus salmoides* | largemouth bass | GCF_014851395.1 | Additional 12 | 0.862 | 284032 | 0.000 | 0.425 |
| *Tachysurus fulvidraco* | yellow catfish | GCF_022655615.1 | Additional 12 | 0.707 | 234731 | 0.000 | 0.380 |
| *Oreochromis aureus* | blue tilapia | GCF_013358895.1 | Additional 12 | 0.983 | 326875 | 0.000 | 0.429 |
| *Siniperca chuatsi* | mandarin fish | GCF_020085105.1 | Additional 12 | 0.718 | 239196 | 0.000 | 0.346 |
| *Silurus asotus* | Amur catfish | GCA_024362625.1 | Additional 12 | 0.384 | 116605 | 0.000 | 0.316 |
| *Carassius auratus* | goldfish | GCF_003368295.1 | Additional 12 | 1.258 | 417171 | 0.000 | 0.399 |
| *Salmo salar* | Atlantic salmon | GCF_905237065.1 | Additional 12 | 2.499 | 832877 | 0.000 | 0.478 |
| *Epinephelus lanceolatus* | giant grouper | GCF_005281545.1 | Additional 12 | 1.07 | 323223 | 0.000 | 0.402 |
| *Cololabis saira* | Pacific saury | GCF_033807715.1 | Additional 12 | 1.111 | 369383 | 0.000 | 0.430 |
| *Larimichthys crocea* | large yellow croaker | GCF_000972845.2 | Additional 12 | 0.604 | 195040 | 0.000 | 0.283 |
| *Trichiurus japonicus* | Japanese cutlassfish | GCA_050140585.1 | Additional 12 | 1.085 | 360898 | 0.000 | 0.432 |
| *Thunnus thynnus* | Atlantic bluefin tuna | GCF_963924715.1 | Additional 12 | 0.792 | 263608 | 0.000 | 0.353 |

**Supplementary Table 2: Species and genome sampling statistics for FishNALM pretraining.** For each species, we report the assembly accession, dataset group, processed genome size, total number of 3-kb windows, and the amount of sequence selected for the FishNALM-8 and FishNALM-20 pretraining datasets. Core 8 species were included in both model series, whereas Additional 12 species were used only for FishNALM-20.

| Species | Assembly accession | 0–0.1 | 0.1–0.2 | 0.2–0.3 | 0.3–0.4 | 0.4–0.5 | 0.5–0.6 | 0.6–0.7 | 0.7–0.8 | 0.8–0.9 | 0.9–1.0 | Total |
| --- | --- | --- | --- | --- | --- | --- | --- | --- | --- | --- | --- | --- |
| *Danio rerio* | GCF_049306965.1 | 6355 | 15137 | 41220 | 80754 | 105019 | 92540 | 59364 | 28606 | 11927 | 37240 | 478162 |
| *Carassius gibelio* | GCF_023724105.1 | 16176 | 82187 | 126172 | 92349 | 57011 | 38668 | 26699 | 18853 | 13825 | 52793 | 524733 |
| *Cyprinus carpio* | GCF_018340385.1 | 10191 | 54639 | 124124 | 126013 | 84333 | 47570 | 26267 | 14437 | 8150 | 7004 | 502728 |
| *Ctenopharyngodon idella* | GCF_019924925.1 | 5900 | 25607 | 55356 | 73397 | 65953 | 40314 | 18269 | 7293 | 2876 | 2122 | 297087 |
| *Mylopharyngodon piceus* | GCA_039654765.1 | 5269 | 22776 | 48030 | 65210 | 61766 | 39566 | 18292 | 6709 | 2582 | 1413 | 271613 |
| *Hypophthalmichthys molitrix* | GCA_037950675.1 | 5492 | 26167 | 58103 | 72915 | 60536 | 33775 | 14429 | 5277 | 2205 | 3663 | 282562 |
| *Hypophthalmichthys nobilis* | GCA_037950665.1 | 5801 | 26375 | 57537 | 72737 | 61882 | 35533 | 15363 | 5829 | 2775 | 3514 | 287346 |
| *Megalobrama amblycephala* | GCF_018812025.1 | 9191 | 30481 | 57441 | 72075 | 72432 | 55634 | 33157 | 15717 | 6871 | 4691 | 357690 |
| *Micropterus salmoides* | GCF_014851395.1 | 23481 | 106862 | 64711 | 34742 | 20160 | 12880 | 8011 | 4818 | 3298 | 5069 | 284032 |
| *Tachysurus fulvidraco* | GCF_022655615.1 | 5707 | 47275 | 64634 | 46999 | 30415 | 17810 | 9686 | 5360 | 3156 | 3689 | 234731 |
| *Oreochromis aureus* | GCF_013358895.1 | 29008 | 131328 | 60540 | 26656 | 19189 | 15010 | 11869 | 8773 | 7297 | 17205 | 326875 |
| *Siniperca chuatsi* | GCF_020085105.1 | 7399 | 80189 | 84989 | 36569 | 13448 | 6765 | 3963 | 2458 | 1619 | 1797 | 239196 |
| *Silurus asotus* | GCA_024362625.1 | 1411 | 19045 | 38990 | 29765 | 15414 | 6685 | 2897 | 1365 | 650 | 383 | 116605 |
| *Carassius auratus* | GCF_003368295.1 | 11915 | 67547 | 112458 | 84658 | 50522 | 31858 | 21021 | 13904 | 9421 | 13867 | 417171 |
| *Salmo salar* | GCF_905237065.1 | 38313 | 73909 | 81332 | 83126 | 87035 | 92385 | 88392 | 78355 | 73218 | 136812 | 832877 |
| *Epinephelus lanceolatus* | GCF_005281545.1 | 13159 | 79912 | 95137 | 64971 | 35811 | 18084 | 9210 | 3891 | 1904 | 1144 | 323223 |
| *Cololabis saira* | GCF_033807715.1 | 22487 | 66560 | 52260 | 52961 | 48513 | 42660 | 32596 | 20749 | 12021 | 18576 | 369383 |
| *Larimichthys crocea* | GCF_000972845.2 | 5617 | 81893 | 72686 | 22056 | 7363 | 2950 | 1255 | 635 | 385 | 200 | 195040 |
| *Trichiurus japonicus* | GCA_050140585.1 | 23033 | 75331 | 72651 | 55735 | 40493 | 29086 | 19628 | 12276 | 8390 | 24275 | 360898 |
| *Thunnus thynnus* | GCF_963924715.1 | 8064 | 89371 | 93729 | 41192 | 15814 | 6415 | 2596 | 1240 | 745 | 4442 | 263608 |

**Supplementary Table 3: Repeat-proportion distribution of candidate 3-kb windows in the processed genomes.**

For each species, we report the number of candidate 3-kb windows in each repeat-proportion bin and the total number of windows.

| Repeat proportion range | Sampling rule | Operational definition |
| --- | --- | --- |
| 0–0.1 | Retain all windows | All windows in this bin were retained. |
| 0.1–0.2 | Sample to the cross- | Windows were sampled to the average number of windows across species in this bin; species with fewer windows than the average retained all available windows. |
| 0.2–0.3 | Retain 70% of the | The number of retained windows was set to 70% of the minimum bin count across species. |
| 0.3–0.4 | Retain 50% of the | The number of retained windows was set to 50% of the minimum bin count across species. |
| 0.4–0.5 | Retain 40% of the | The number of retained windows was set to 40% of the minimum bin count across species. |
| 0.5–0.6 | Retain 30% of the | The number of retained windows was set to 30% of the minimum bin count across species. |
| 0.6–0.7 | Retain 20% of the | The number of retained windows was set to 20% of the minimum bin count across species. |
| 0.7–0.8 | Retain 10% of the | The number of retained windows was set to 10% of the minimum bin count across species. |
| 0.8–0.9 | Retain 10% of the | The number of retained windows was set to 10% of the minimum bin count across species. |
| 0.9–1.0 | Retain 10% of the | The number of retained windows was set to 10% of the minimum bin count across species. |

**Supplementary Table 4: Sampling rules across repeat-proportion bins for FishNALM pretraining.**

For each repeat-proportion range, we report the sampling rule and operational definition used for window selection in the FishNALM pretraining datasets.

| Model | Architecture | Params | Tokenization | Max length (tokens) | Pretraining scope |
| --- | --- | --- | --- | --- | --- |
| DNABERT-1 | Transformer | 89M | 6-mer | 512 tokens | human genome |
| DNABERT-2 | Transformer | 117M | BPE | 128 tokens | 135-species multi-species genomes |
| NT (human reference) | Transformer | 500M | 6-mer | 1,000 tokens | human reference genome |
| NT (1000 Genomes) | Transformer | 500M/ 2.5B | 6-mer | 1,000 tokens | 3,202 genetically diverse human genomes |
| NT (multi-species) | Transformer | 2.5B | 6-mer | 1,000 tokens | 850 genomes |
| NT-v2 (multi-species) | Transformer | 50M/100M/ 250M/500M | 6-mer | 2,048 tokens | 850 genomes |
| GENA-LM | Transformer | 110M/ 336M | BPE | 512 / 4096 tokens | human; multispecies / taxon-specific variants available |
| HyenaDNA | Hyena | 54.6M | single-nucleotide | 1,000,000 tokens | human reference genome (HG38) |
| Caduceus | Mamba | 7.73M | single-nucleotide | 131,072 tokens | human reference genome |
| PlantCaduceus | Mamba | 20M/40M/ 112M/225M | single-nucleotide | 512 tokens | 16 angiosperm genomes |
| PlantCAD2 | Mamba2 | 88M/311M/694M | single-nucleotide | 8,192 tokens | 65 angiosperm genomes |
| AgroNT | Transformer | 1B | 6-mer | 1,024 tokens | 48 plant species |
| Evo | StripedHyena | 7B | byte-level single-nucleotide | 131,072 tokens | 2.7 million prokaryotic and phage genomes |
| Evo 2 | StripedHyena 2 | 1B/7B/ 20B/40B | single-nucleotide | 1,000,000 tokens | all domains of life |
| FishNALM | Transformer | 90M/310M | 6-mer + BPE | 512 tokens | 8 cyprinid genomes / 20 diverse fish genomes |

**Supplementary Table 5: Summary of representative genomic foundation models.**

For each model, we report the architecture, number of parameters, tokenization, maximum input length and pretraining scope.

| Task | FishNALM-8 | FishNALM-8L | FishNALM-20 | FishNALM-20L | DNABERT-1 | DNABERT-2 | NT_v1-500m | NT_v1-2.5b | NT_v2-50m | NT_v2-250m | NT_v2-500m | Hyena | Caduceus | Eov2-7b |
| --- | --- | --- | --- | --- | --- | --- | --- | --- | --- | --- | --- | --- | --- | --- |
| H3K4me1 | 0.86 | 0.88 | 0.85 | 0.87 | 0.77 | 0.83 | 0.81 | 0.79 | 0.81 | 0.84 | 0.85 | 0.80 | 0.83 | 0.77 |
| H3K4me3 | 0.79 | 0.82 | 0.79 | 0.81 | 0.68 | 0.77 | 0.73 | 0.75 | 0.73 | 0.78 | 0.79 | 0.73 | 0.77 | 0.70 |
| H3K9me3 | 0.64 | 0.66 | 0.64 | 0.63 | 0.40 | 0.61 | 0.50 | 0.50 | 0.50 | 0.59 | 0.62 | 0.53 | 0.54 | 0.51 |
| H3k27ac | 0.71 | 0.75 | 0.71 | 0.72 | 0.57 | 0.71 | 0.61 | 0.62 | 0.63 | 0.69 | 0.70 | 0.62 | 0.68 | 0.62 |
| H3K27me3 | 0.79 | 0.82 | 0.79 | 0.81 | 0.61 | 0.78 | 0.64 | 0.62 | 0.63 | 0.72 | 0.73 | 0.68 | 0.75 | 0.58 |
| CTCF | 0.92 | 0.94 | 0.93 | 0.94 | 0.89 | 0.91 | 0.76 | 0.82 | 0.78 | 0.90 | 0.91 | 0.81 | 0.90 | 0.80 |
| Pou5f1 | 0.81 | 0.82 | 0.81 | 0.82 | 0.64 | 0.79 | 0.63 | 0.64 | 0.63 | 0.68 | 0.70 | 0.67 | 0.70 | 0.80 |
| Sox2 | 0.83 | 0.85 | 0.81 | 0.86 | 0.73 | 0.79 | 0.68 | 0.64 | 0.65 | 0.68 | 0.73 | 0.75 | 0.77 | 0.61 |
| Core promoter | 0.79 | 0.81 | 0.78 | 0.81 | 0.73 | 0.78 | 0.63 | 0.68 | 0.69 | 0.71 | 0.79 | 0.63 | 0.75 | 0.76 |
| Core promoter (TATA) | 0.75 | 0.77 | 0.79 | 0.78 | 0.57 | 0.69 | 0.55 | 0.56 | 0.54 | 0.57 | 0.52 | 0.56 | 0.62 | 0.69 |
| Core promoter (non-TATA) | 0.79 | 0.80 | 0.78 | 0.82 | 0.70 | 0.76 | 0.55 | 0.65 | 0.65 | 0.70 | 0.76 | 0.63 | 0.74 | 0.65 |
| Promoter | 0.86 | 0.89 | 0.86 | 0.88 | 0.39 | 0.83 | 0.67 | 0.71 | 0.67 | 0.78 | 0.86 | 0.65 | 0.77 | 0.59 |
| Promoter (TATA) | 0.81 | 0.88 | 0.80 | 0.86 | 0.25 | 0.62 | 0.38 | 0.28 | 0.34 | 0.48 | 0.44 | 0.47 | 0.49 | 0.72 |
| Promoter (non-TATA) | 0.83 | 0.88 | 0.85 | 0.88 | 0.45 | 0.79 | 0.68 | 0.72 | 0.62 | 0.76 | 0.84 | 0.59 | 0.70 | 0.71 |
| Splicing (acceptor) | 0.95 | 0.96 | 0.95 | 0.96 | 0.91 | 0.93 | 0.94 | 0.96 | 0.94 | 0.97 | 0.98 | 0.88 | 0.91 | 0.39 |
| Splicing (donor) | 0.97 | 0.98 | 0.97 | 0.97 | 0.95 | 0.94 | 0.95 | 0.96 | 0.96 | 0.96 | 0.99 | 0.86 | 0.92 | 0.82 |
| Splicing (both) | 0.97 | 0.98 | 0.98 | 0.98 | 0.96 | 0.95 | 0.97 | 0.97 | 0.96 | 0.98 | 0.98 | 0.92 | 0.92 | 0.87 |
| Average | 0.83 | 0.85 | 0.83 | 0.85 | 0.66 | 0.79 | 0.69 | 0.70 | 0.69 | 0.75 | 0.78 | 0.69 | 0.75 | 0.68 |

**Supplementary Table 6: Mean MCC across the 17 FishGUE tasks for FishNALM and baseline models.**

For each task, values represent the average Matthews correlation coefficient (MCC) across three independent runs. The final row reports the mean MCC across all 17 tasks for each model.

| Species | Task | FishNALM-8 | FishNALM -8L | FishNALM -20 | FishNALM -20L | NT_v2-500m |
|---|---|---|---|---|---|---|
| *Carassius auratus* | Splicing (acceptor) | 0.9477 | 0.9684 | 0.9508 | 0.9722 | 0.9761 |
| *Carassius auratus* | Splicing (donor) | 0.9593 | 0.9751 | 0.9652 | 0.9741 | 0.9860 |
| *Carassius auratus* | Splicing (both) | 0.9671 | 0.9870 | 0.9772 | 0.9851 | 0.9820 |
| *Carassius gibelio* | Splicing (acceptor) | 0.9614 | 0.9701 | 0.9722 | 0.9771 | 0.9820 |
| *Carassius gibelio* | Splicing (donor) | 0.9660 | 0.9700 | 0.9670 | 0.9670 | 0.9830 |
| *Carassius gibelio* | Splicing (both) | 0.9680 | 0.9800 | 0.9681 | 0.9730 | 0.9801 |
| *Cololabis saira* | Splicing (acceptor) | 0.9515 | 0.9661 | 0.9672 | 0.9760 | 0.9770 |
| *Cololabis saira* | Splicing (donor) | 0.9632 | 0.9851 | 0.9750 | 0.9771 | 0.9910 |
| *Cololabis saira* | Splicing (both) | 0.9642 | 0.9711 | 0.9674 | 0.9723 | 0.9910 |
| *Ctenopharyngodon idella* | Splicing (acceptor) | 0.9673 | 0.9660 | 0.9643 | 0.9721 | 0.9680 |
| *Ctenopharyngodon idella* | Splicing (donor) | 0.9601 | 0.9760 | 0.9582 | 0.9771 | 0.9800 |
| *Ctenopharyngodon idella* | Splicing (both) | 0.9611 | 0.9760 | 0.9692 | 0.9801 | 0.9780 |
| *Cyprinus carpio* | Splicing (acceptor) | 0.9517 | 0.9791 | 0.9671 | 0.9771 | 0.9820 |
| *Cyprinus carpio* | Splicing (donor) | 0.9633 | 0.9742 | 0.9683 | 0.9791 | 0.9870 |
| *Cyprinus carpio* | Splicing (both) | 0.9662 | 0.9771 | 0.9722 | 0.9722 | 0.9790 |
| *Danio rerio* | Splicing (acceptor) | 0.9680 | 0.9830 | 0.9700 | 0.9750 | 0.9830 |
| *Danio rerio* | Splicing (donor) | 0.9691 | 0.9790 | 0.9680 | 0.9780 | 0.9840 |
| *Danio rerio* | Splicing (both) | 0.9630 | 0.9760 | 0.9751 | 0.9810 | 0.9790 |
| *Epinephelus lanceolatus* | Splicing (acceptor) | 0.9459 | 0.9702 | 0.9586 | 0.9751 | 0.9790 |
| *Epinephelus lanceolatus* | Splicing (donor) | 0.9781 | 0.9731 | 0.9751 | 0.9860 | 0.9920 |
| *Epinephelus lanceolatus* | Splicing (both) | 0.9761 | 0.9840 | 0.9781 | 0.9870 | 0.9900 |
| *Larimichthys crocea* | Splicing (acceptor) | 0.9250 | 0.9547 | 0.9422 | 0.9593 | 0.9682 |
| *Larimichthys crocea* | Splicing (donor) | 0.9564 | 0.9623 | 0.9526 | 0.9742 | 0.9801 |
| *Larimichthys crocea* | Splicing (both) | 0.9556 | 0.9723 | 0.9595 | 0.9694 | 0.9840 |
| *Megalobrama amblycephala* | Splicing (acceptor) | 0.9553 | 0.9731 | 0.9602 | 0.9791 | 0.9700 |
| *Megalobrama amblycephala* | Splicing (donor) | 0.9771 | 0.9860 | 0.9771 | 0.9840 | 0.9940 |
| *Megalobrama amblycephala* | Splicing (both) | 0.9710 | 0.9760 | 0.9721 | 0.9731 | 0.9810 |
| *Micropterus salmoides* | Splicing (acceptor) | 0.9586 | 0.9781 | 0.9674 | 0.9831 | 0.9850 |
| *Micropterus salmoides* | Splicing (donor) | 0.9586 | 0.9683 | 0.9614 | 0.9772 | 0.9840 |
| *Micropterus salmoides* | Splicing (both) | 0.9663 | 0.9791 | 0.9762 | 0.9771 | 0.9900 |
| *Oreochromis aureus* | Splicing (acceptor) | 0.9383 | 0.9702 | 0.9604 | 0.9753 | 0.9741 |
| *Oreochromis aureus* | Splicing (donor) | 0.9692 | 0.9801 | 0.9704 | 0.9821 | 0.9920 |
| *Oreochromis aureus* | Splicing (both) | 0.9674 | 0.9762 | 0.9644 | 0.9743 | 0.9890 |
| *Pelteobagrus fulvidraco* | Splicing (acceptor) | 0.9407 | 0.9631 | 0.9514 | 0.9603 | 0.9721 |
| *Pelteobagrus fulvidraco* | Splicing (donor) | 0.9572 | 0.9731 | 0.9533 | 0.9680 | 0.9860 |
| *Pelteobagrus fulvidraco* | Splicing (both) | 0.9550 | 0.9690 | 0.9572 | 0.9701 | 0.9860 |
| *Salmo salar* | Splicing (acceptor) | 0.9492 | 0.9681 | 0.9674 | 0.9537 | 0.9780 |
| *Salmo salar* | Splicing (donor) | 0.9510 | 0.9771 | 0.9528 | 0.9606 | 0.9920 |
| *Salmo salar* | Splicing (both) | 0.9661 | 0.9801 | 0.9654 | 0.9682 | 0.9840 |
| *Siniperca chuatsi* | Splicing (acceptor) | 0.9428 | 0.9631 | 0.9583 | 0.9750 | 0.9730 |
| *Siniperca chuatsi* | Splicing (donor) | 0.9673 | 0.9722 | 0.9694 | 0.9762 | 0.9880 |
| *Siniperca chuatsi* | Splicing (both) | 0.9664 | 0.9711 | 0.9683 | 0.9761 | 0.9810 |
| *Thunnus thynnus* | Splicing (acceptor) | 0.9557 | 0.9742 | 0.9644 | 0.9741 | 0.9771 |
| *Thunnus thynnus* | Splicing (donor) | 0.9722 | 0.9890 | 0.9772 | 0.9890 | 0.9880 |
| *Thunnus thynnus* | Splicing (both) | 0.9732 | 0.9781 | 0.9762 | 0.9801 | 0.9900 |

**Supplementary Table 7: Species-level MCCs for splice-site prediction across 15 fish species.**

For each species and task, we report the Matthews correlation coefficient (MCC) of FishNALM and NT_v2-500m on acceptor, donor and both splice-site prediction tasks.

| Element | Source | Fragment length (bp) | Mean Percentage of Sequence Length belonging to this element |
| --- | --- | --- | --- |
| Splicing (donor) | GTF splice junctions | 64 | 2.13% |
| Splicing (acceptor) | GTF splice junctions | 64 | 2.13% |
| Promoter | EPD promoters | 300 | 10.00% |
| TF_BS (CTCF) | CTCF peaks | 96 | 3.20% |
| Exon_body | GTF coding exons | Variable | 21.45% |
| Intron_body | GTF introns | Variable | 85.85% |

**Supplementary Table 8: Functional element statistics for the attention enrichment analysis.**

For each element, we report the source annotation, fragment length and the mean percentage of sequence length belonging to that element.

| Model | Element | Total specialized heads | Fraction of all heads (%) | Mean delta of specialized heads | Max delta | Peak layer |
| --- | --- | --- | --- | --- | --- | --- |
| FishNALM-8 | Splicing (acceptor) | 1 | 0.694 | 0.017767 | 0.017767 | L7 |
| FishNALM-8 | TF_BS (CTCF) | 3 | 2.083 | 0.030017 | 0.037001 | L10 |
| FishNALM-8 | Splicing (donor) | 2 | 1.389 | 0.017733 | 0.017967 | L7 |
| FishNALM-8 | Exon_body | 12 | 8.333 | 0.068523 | 0.138804 | L5 |
| FishNALM-8 | Intron_body | 13 | 9.028 | 0.057619 | 0.086033 | L10 |
| FishNALM-8 | Promoter | 5 | 3.472 | 0.058541 | 0.086954 | L10 |
| FishNALM-8L | Splicing (acceptor) | 18 | 4.688 | 0.019196 | 0.026518 | L15 |
| FishNALM-8L | TF_BS (CTCF) | 7 | 1.823 | 0.022675 | 0.028347 | L10 |
| FishNALM-8L | Splicing (donor) | 19 | 4.948 | 0.017763 | 0.023151 | L15 |
| FishNALM-8L | Exon_body | 19 | 4.948 | 0.067451 | 0.108892 | L10 |
| FishNALM-8L | Intron_body | 5 | 1.302 | 0.045039 | 0.052862 | L21 |
| FishNALM-8L | Promoter | 10 | 2.604 | 0.045259 | 0.0774 | L10 |
| FishNALM-20 | Splicing (acceptor) | 0 | 0 | NA | NA | NA |
| FishNALM-20 | TF_BS (CTCF) | 1 | 0.694 | 0.02347 | 0.02347 | L3 |
| FishNALM-20 | Splicing (donor) | 1 | 0.694 | 0.015397 | 0.015397 | L7 |
| FishNALM-20 | Exon_body | 12 | 8.333 | 0.067044 | 0.129812 | L6 |
| FishNALM-20 | Intron_body | 9 | 6.25 | 0.057875 | 0.085234 | L10 |
| FishNALM-20 | Promoter | 2 | 1.389 | 0.036644 | 0.037097 | L6 |
| FishNALM-20L | Splicing (acceptor) | 4 | 1.042 | 0.017324 | 0.018326 | L18 |
| FishNALM-20L | TF_BS (CTCF) | 4 | 1.042 | 0.022469 | 0.024549 | L7 |
| FishNALM-20L | Splicing (donor) | 1 | 0.26 | 0.015885 | 0.015885 | L16 |
| FishNALM-20L | Exon_body | 5 | 1.302 | 0.058203 | 0.066705 | L9 |
| FishNALM-20L | Intron_body | 9 | 2.344 | 0.048134 | 0.063308 | L7 |
| FishNALM-20L | Promoter | 3 | 0.781 | 0.057253 | 0.076932 | L11 |

**Supplementary Table 9: Summary statistics of specialized attention heads in FishNALM.**

For each model and element, we report the number of specialized heads, their fraction among all heads, the mean and maximum delta values, and the peak layer.
